# MRN and the BRCA1-WRN-exonuclease axis remove DNA-PK from DNA ends to promote homologous recombination

**DOI:** 10.64898/2026.12.18.775102

**Authors:** Ilaria Ceppi, Szymon Aleksander Barwacz, Rafael Cazorla, Marie-Jeanne Pillaire, Pradeep Sathyanarayana, Silvia Hormeño, Julien Karazi, Sayma Zahid, Akshay Jayachandran, Roshan Thakur, Clara Aicart-Ramos, Ángel Rivera-Calzada, Mauro Modesti, Jean-Baptiste Charbonnier, Virginie Ropars, Joseph John Loparo, Patrick Calsou, Sébastien Britton, Fernando Moreno-Herrero, Raphael Guérois, Ying Liu, Petr Cejka

## Abstract

DNA double-strand breaks (DSBs) are repaired either by non-homologous end-joining (NHEJ) or resection-driven homologous recombination (HR)^1,2^. To facilitate access to DSB ends for the resection machinery, the NHEJ factor DNA-PK must be removed from DSB ends, although how this is achieved is not fully understood^3,4^. Here, we reconstitute a pathway that removes DNA-PK from DNA ends and promotes HR. Our data reveal that the WRN 3’-5’ exonuclease efficiently removes DNA-PK from DSBs following MRN-CtIP-mediated incision, and that this activity is stimulated by BRCA1 and depends on the interaction between WRN and KU. Single-molecule biochemistry confirms that WRN shortens the lifetime of KU-DNA complexes. Furthermore, cellular analyses show that WRN promotes KU removal from replication-associated DSBs, and WRN-KU interactions are required for HR-mediated mitotic DNA synthesis (MiDAS). We show that Werner syndrome-associated mutations in the WRN exonuclease domain impair DNA-PK displacement from DNA ends. We therefore propose a model in which MRN-CtIP incision licenses WRN exonuclease, stimulated by BRCA1, to remove DNA-PK from DSBs to initiate HR. WRN helicase then acts later in long-range resection^5,6^. Together, our data provide insights into how BRCA1 channels NHEJ intermediates towards HR, and how WRN dysfunction may contribute to genome instability and premature aging.

## Introduction

DNA double-strand breaks (DSBs) can be repaired through KU-dependent non-homologous end joining (NHEJ) or via KU-independent pathways that rely to varying extents on DNA end resection. Short-range resection is required for microhomology-mediated end joining (MMEJ), whereas long-range resection is typically additionally necessary for homologous recombination (HR), break-induced replication (BIR), and the highly mutagenic process known as single-strand annealing (SSA)^1^. These DSB repair pathways differ markedly in their ability to process diverse DNA end architectures, requirement for a homologous DNA template, dependence on a second DNA end, and mutagenic potential^7^. Consequently, proper DSB repair pathway choice is essential for maintaining genome stability, as only the HR pathway is potentially error-free.

Traditionally, DSB repair pathway choice was thought to depend on a competition between KU and DNA end resection factors: KU binding would direct DSBs toward NHEJ, while resection factors would commit repair to HR or other resection-dependent pathways^2,8–10^. However, this simple competition model has been challenged by evidence showing that KU is recruited to DSBs extremely rapidly and kinetically outcompetes resection factors^10–13^, supported by very high KU and DNA-PK levels in human cells^14,15^. Certain DSBs, such as those arising from collapsed replication forks, are single-ended and therefore incompatible with NHEJ^16^, and rely on KU/DNA-PK displacement.

To resect DSBs bound by KU, the MRN complex (MRE11-RAD50-NBS1) in conjunction with phosphorylated CtIP (pCtIP) first incises the 5’-terminated DNA strand on the end-distal side of the KU block^17^. This reaction is stimulated by both the catalytic subunit of DNA-dependent protein kinase (DNA-PKcs)^3^ and ATM kinase activity^18^. The resulting DNA incisions provide entry sites for long-range resection performed by the nucleases EXO1 or DNA2, the latter acting with a RecQ-family helicase, either Bloom (BLM) or Werner (WRN). BRCA1-BARD1 promotes long-range resection by stimulating the activities of both EXO1 and the BLM/WRN helicases^5,6^. The MRN-pCtIP incision also enables the 3′-5′ exonuclease activity of MRN to proceed toward the DSB, contributing to KU-DNA-PKcs displacement. Although MRN can remove KU, this process is inefficient, suggesting that additional mechanisms facilitate KU eviction^3,4^.

Mutations in WRN helicase cause a premature-aging disorder known as Werner syndrome (WS), yet the molecular mechanisms underlying WRN’s protective role against accelerated aging remain incompletely understood^19^. Among the human RecQ helicases, WRN is unique as it contains both 3′-5′ exonuclease and helicase activities, residing in distinct domains. Analyses of WS-associated missense mutations indicate that both enzymatic functions are essential^20,21^. WRN contains two conserved KU-binding motifs (KBMs), located within its N- and C-termini^22^. KU has been shown to stimulate WRN exonuclease activity^23–26^, although the biological significance of this stimulation is unknown. WRN has been proposed to aid NHEJ nucleolytically by processing DNA ends or structurally by facilitating synapsis of KU-bound DSBs^26^; however, WRN-deficient cells show no IR sensitivity and most reports failed to find clear NHEJ defects^19^. A recent structural study revealed that WRN binds KU on the end-distal side of a DSB, making a role in DSB trimming or synapsis in NHEJ unlikely^27^. Here, using reconstituted ensemble, single-molecule biochemistry as well as cellular analyses, we demonstrate that WRN’s exonuclease activity directly promotes the removal of KU-DNA-PKcs from DSBs, acting in conjunction with the BRCA1-C complex (BRCA1-BARD1-MRN-CtIP) to channel non-productive NHEJ intermediates towards HR.

## Results

### KU promotes WRN exonuclease activity at DNA double-strand breaks

WRN contains two conserved KU-binding motifs (KBMs) located at its N- and C-termini, whose functions remained unclear (Fig. 1a)^22^. WRN binds KU on its face oriented away from the DNA break, making a direct role of WRN in DNA synapsis and NHEJ unlikely^27^. Previous work showed that KU enhances the exonuclease activity of WRN on a short, oligonucleotide-based DNA substrates, with blunt or overhanged DSBs^23–26^, although the relevance of this reaction was not clear. We hypothesize that WRN exonuclease activity may facilitate KU displacement from DNA ends to channel repair towards resection and HR^28^.

**Figure 1.**
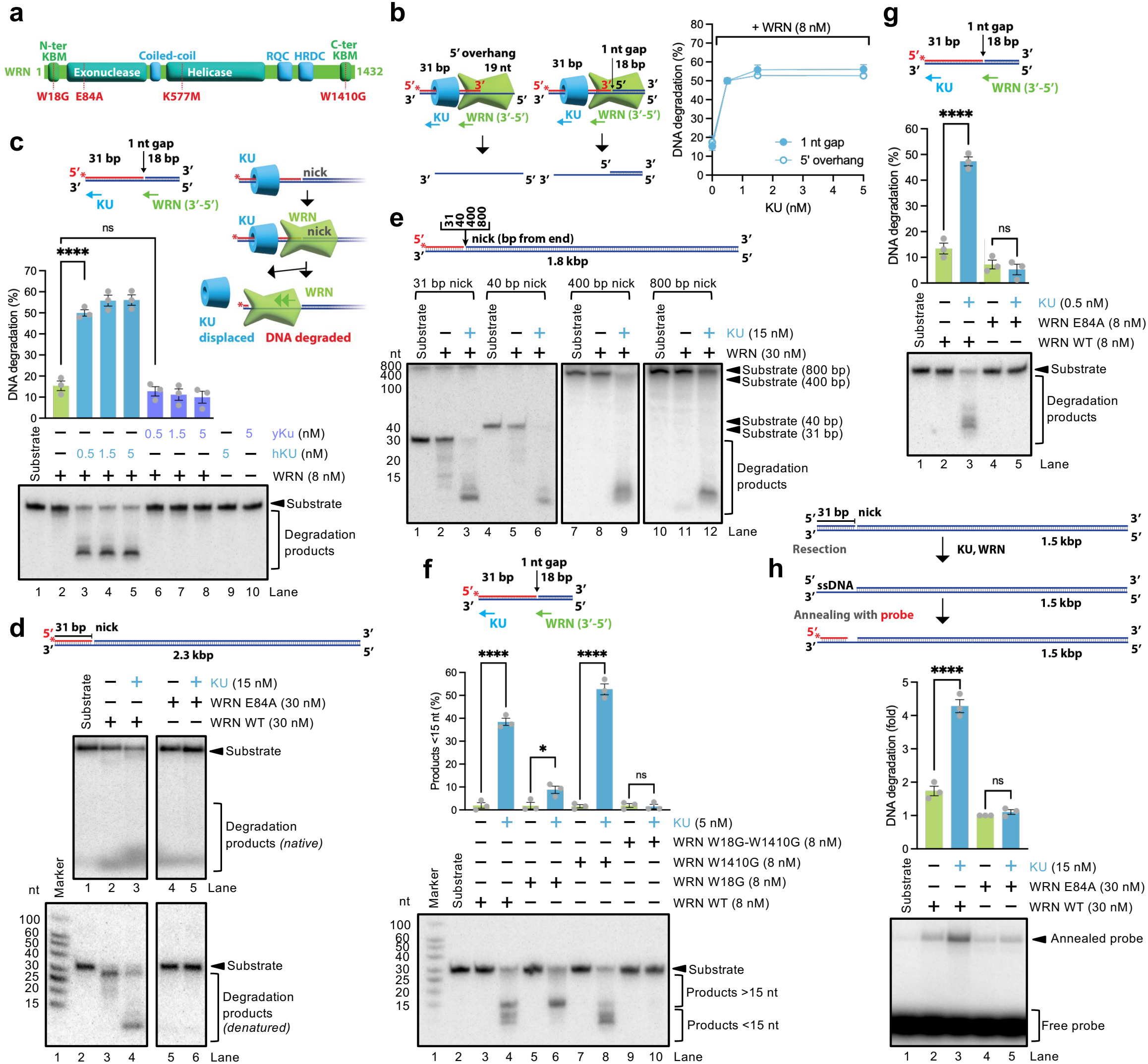
KU promotes WRN exonuclease activity at DNA double-strand breaks. **a**, Cartoon of the primary structure of the WRN protein. Point mutants used in this study are highlighted. **b**, Left, a schematic of the exonuclease assay performed with a 5ꞌ overhang or 1 nt gap DNA substrates. Right, quantitation of DNA degradation from exonuclease assays such as shown in c (lanes 2-5) and in Supplementary Fig. 1e (lanes 2-5). Averages shown; error bars, SEM; n=3. **c**, Exonuclease assays with WRN, in the absence or presence of the human KU (hKU) complex (blue) or the yeast Ku (yKu) complex (green), on a 1 nt gap DNA substrate. Top, a schematic of the assay. Red asterisk (*) represents the position of the radioactive label. Middle, quantitation of DNA degradation. Averages shown; error bars, SEM; n=3. (ns) *P*=0.65 (not significant), (****) *P*<0.0001, ordinary one-way ANOVA followed by Sidak multiple t-test. Bottom, a representative assay. **d**, Exonuclease assays with WRN wild type (WT) or exonuclease-dead (E84A), in the absence or presence of KU, on a nicked 2.3 kbp-long DNA substrate. Top, a schematic of the substrate. Red asterisk (*) represents the position of the radioactive label. Middle, a representative assay analyzed by native agarose gel electrophoresis. Bottom, the same representative assay as above, but analyzed by denaturing polyacrylamide gel electrophoresis. **e**, Exonuclease assays with WRN, in the absence or presence of KU, on a 1.8 kbp-long DNA substrate with a nick at different distances from the 5ꞌ end. Top, a schematic of the substrate. Red asterisk (*) represents the position of the radioactive label. Bottom, representative assays. **f**, Exonuclease assays with WRN wild type (WT) or KU-binding motif (KBM) mutants (W18G, W1410G or W18G-W1410G), in the absence or presence of KU, on a 1 nt gap DNA substrate, performed at 100 mM NaCl. Top, a schematic of the substrate. Red asterisk (*) represents the position of the radioactive label. Middle, quantitation of DNA degradation products <15 nt. Averages shown; error bars, SEM; n=3. (ns) *P*=0.99 (not significant), (*) *P*=0.014, (****) *P*<0.0001, ordinary one-way ANOVA followed by Sidak multiple t-test. Bottom, a representative assay. **g**, Exonuclease assays with WRN wild type (WT) or exonuclease-dead (E84A), in the absence or presence of KU, on a 1 nt gap DNA substrate. Top, a schematic of the substrate. Red asterisk (*) represents the position of the radioactive label. Middle, quantitation of DNA degradation. Averages shown; error bars, SEM; n=3. (ns) *P*=0.93 (not significant), (****) *P*<0.0001, ordinary one-way ANOVA followed by Sidak multiple t-test. Bottom, a representative assay. **h**, Hot annealing assays with WRN wild type (WT) or exonuclease-dead (E84A), in the absence or presence of KU, on a nicked 1.5 kbp-long DNA substrate. Top, a schematic of the assay. Red asterisk (*) represents the position of the radioactive label. Middle, quantitation of DNA degradation normalized to WRN E84A alone (lane 4). Averages shown; error bars, SEM; n=3. (ns) *P*=0.81 (not significant), (****) *P*<0.0001, ordinary one-way ANOVA followed by Sidak multiple t-test. Bottom, a representative assay.

To test this model, we used purified recombinant proteins (Supplementary Fig. 1a,b) and compared KU-dependent stimulation of WRN exonuclease activity on two DNA substrates. The first was the same as the previously used DNA overhang structure (Fig. 1b, left side)^27^. The second was a related but dsDNA with a 1 nt gap on the 5′-terminated strand at a corresponding distance (31 bp) from the blunt DSB (Fig. 1b, right side). The latter structure mimics a product generated by MRN–CtIP-dependent incision of DSBs adjacent to protein blocks and thus represents a known DNA end resection intermediate^17^. KU stimulated WRN exonuclease activity equally on both DNA substrates (Fig. 1b,c and Supplementary Fig. 1c-e), indicating that a DNA overhang is not required for WRN to engage the substrate, and be stimulated by KU. To rule out potential artifacts caused by two closely spaced DSBs in the oligonucleotide-based substrates, we next used a 2.3 kbp-long dsDNA molecule nicked 31 bp away from one end. Also in this setup, KU strongly stimulated degradation of the nicked DNA segment by the 3’-5’ exonuclease activity of WRN (Fig. 1d). The 5′-end degradation was dependent on the pre-existing incision in the 5′-terminated strand (Supplementary Fig. 1f), although KU binding was not affected by the presence of the nick (Supplementary Fig. 1g,h). Interestingly, KU could stimulate the WRN exonuclease activity up to about 400 bp from the end (Fig. 1e).

The stimulation of WRN by human KU was highly specific: non-cognate *S. cerevisiae* Ku failed to stimulate human WRN (Fig. 1c and Supplementary Fig. 1b,e), even though both human and yeast KU/Ku displayed similar affinities for DSBs (Supplementary Fig. 1i,j). Human KU instead inhibited the activity of bacterial ExoIII, another 3′-5′ exonuclease, supporting the specificity of the cognate human WRN-KU interaction (Supplementary Fig. 1k). Furthermore, simultaneous mutation of both WRN KBMs (WRN W18G-W1410G) completely abolished the functional interaction with KU, demonstrating that KU-mediated stimulation of WRN depends on the conserved contact points mediated by the KBMs (Fig. 1f and Supplementary Fig. 1l). The WRN W18G-W1410G mutant was not impaired in DNA unwinding and intrinsic exonuclease activity in the absence of KU (Supplementary Fig. 1m,n)^27^, confirming that the KBM mutations are separation-of-function alleles specifically disrupting the WRN-KU interaction. Subsequent analysis of the individual KBM mutants revealed that the N-terminal KBM plays a more prominent role than the C-terminal KBM (Fig. 1f), as it is more likely to help orient WRN exonuclease domain facing towards KU. The KU-stimulated nuclease activity was intrinsic to WRN exonuclease domain, as nuclease-deficient WRN E84A exhibited no activity (Fig. 1d,g and Supplementary Fig. 1o), as expected.

WRN-mediated processing of KU-bound ends generates free 3′ overhangs (Fig. 1h), as demonstrated by an assay that monitors annealing of a ssDNA probe to the end-proximal region (Fig. 1h). Collectively, these results demonstrate that KU promotes WRN’s 3′-5′ exonuclease activity on DNA substrates containing a pre-existing incision in the 5′-terminated strand. This stimulation depends on conserved WRN-KU interaction motifs. The WRN exonuclease creates 3′ overhangs, which likely inhibit NHEJ and channel DSB repair towards homology-directed pathways.

### BRCA1-BARD1 promotes WRN exonuclease activity to remove KU from DSBs

BRCA1-BARD1 promotes HR over NHEJ by both counteracting 53BP1 and its effectors and by directly stimulating DNA end resection^5,6,29^. In long-range resection by DNA2, BRCA1-BARD1 promotes the WRN/BLM helicase activity^5,6^. To test whether BRCA1-BARD1 also stimulates WRN exonuclease activity that could lead to KU eviction from DNA ends, we performed nuclease assays using limiting concentrations of WRN together with recombinant BRCA1-BARD1 (Fig. 2a,b and Supplementary Fig. 2a-c). We observed that BRCA1-BARD1 dramatically stimulated WRN exonuclease activity on KU-blocked DSBs, using the nicked DNA substrate (Fig. 2a,b and Supplementary Fig. 2a-c). In contrast, BRCA1-BARD1 did not enhance WRN exonuclease activity in the absence of KU (Supplementary Fig. 2b,d). We next found that the N-terminal KU-binding motif (KBM) of WRN, located adjacent to its exonuclease domain, was essential for BRCA1-BARD1 to promote WRN exonuclease activity on KU-blocked ends (Fig. 2c), suggesting collectively that BRCA1-BARD1 and WRN form a functional complex acting specifically on KU-blocked DSBs.

**Figure 2.**
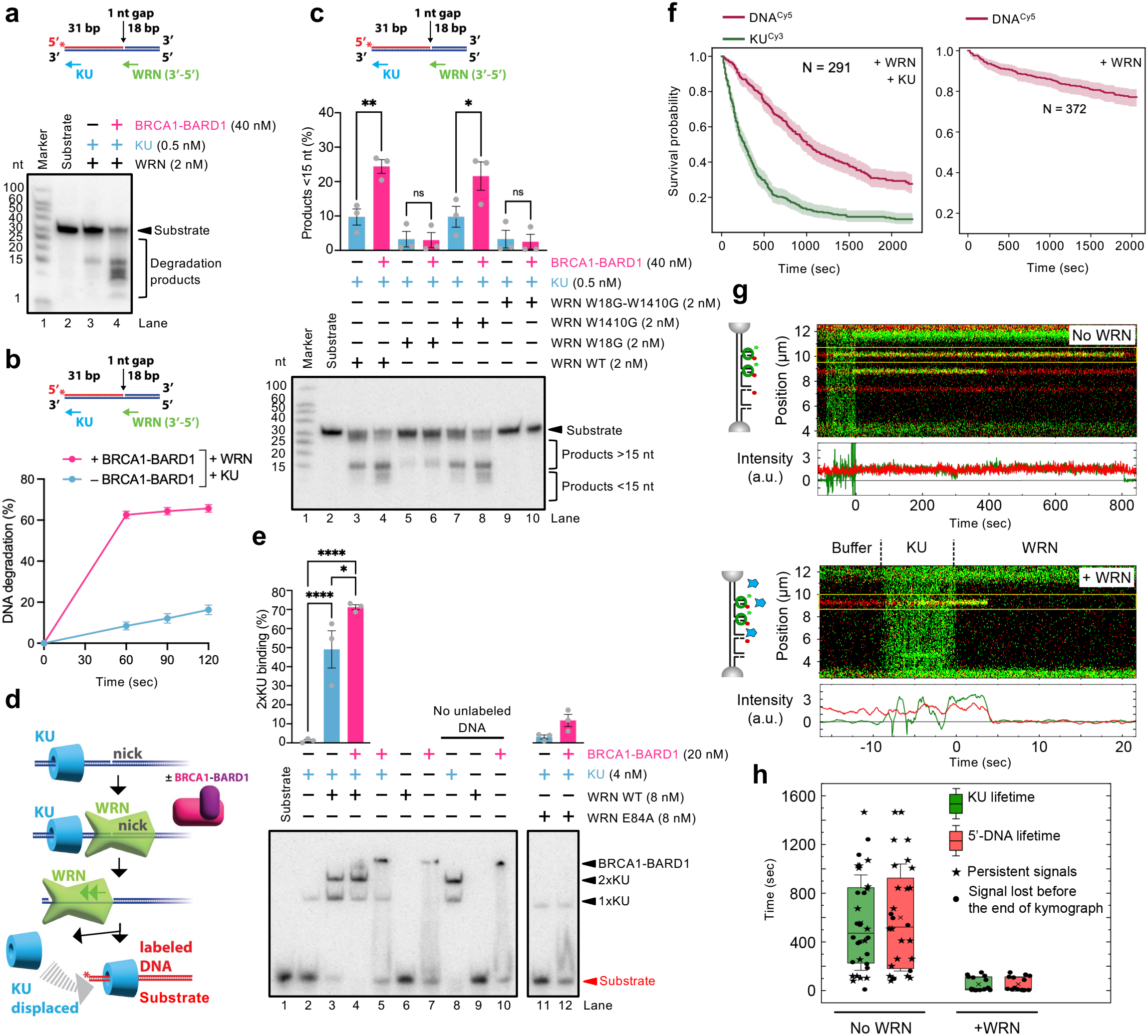
BRCA1–BARD1 promotes WRN exonuclease activity to remove KU from DSBs. **a**, Exonuclease assays with WRN and KU, in the absence or presence of BRCA1-BARD1, on a 1 nt gap DNA substrate. Top, a schematic of the substrate. Red asterisk (*) represents the position of the radioactive label. Bottom, a representative assay. **b**, Kinetic exonuclease assays with WRN and KU, in the absence or presence of BRCA1-BARD1, on a 1 nt gap DNA substrate. Top, a schematic of the substrate. Red asterisk (*) represents the position of the radioactive label. Bottom, quantitation of DNA degradation from assays such as shown in Supplementary Fig. 2c. Averages shown; error bars, SEM; n=3. **c**, Exonuclease assays with WRN wild type (WT) or KU-binding motif (KBM) mutants (W18G, W1410G or W18G-W1410G) and KU, in the absence or presence of BRCA1-BARD1, on a 1 nt gap DNA substrate, performed at 100 mM NaCl. Top, a schematic of the substrate. Red asterisk (*) represents the position of the radioactive label. Middle, quantitation of DNA degradation products <15 nt. Averages shown; error bars, SEM; n=3. (ns) *P*>0.99 (for lanes 5 vs. 6) or *P*=0.99 (for lanes 9 vs. 10) (not significant), (*) *P*=0.025, (**) *P*=0.0051, ordinary one-way ANOVA followed by Sidak multiple t-test. Bottom, a representative assay. **d**, Schematic of the KU displacement assays performed with WRN, in the absence or presence of BRCA1-BARD1 (see text for details). **e**, KU displacement assays in the absence or presence of WRN wild type (WT) or exonuclease-dead (E84A) and BRCA1-BARD1, on a 1 nt gap DNA substrate. Top, quantitation of 2xKU binding (labeled substrate bound by two KU complexes). Averages shown; error bars, SEM; n=3. (*) *P*=0.022, (****) *P*<0.0001, ordinary one-way ANOVA followed by Sidak multiple t-test. Bottom, a representative assay. **f**, Left, DNA (magenta) and KU (green) survival probability in the presence of both WRN and KU. Right, DNA (magenta) survival probability in the presence of WRN. Shaded area represents 95% confidence interval. **g**, Representative kymographs in which 5ꞌ end ATTO647N labelled DNA is transiently exposed to KU-JF549i (green shaded region) and subsequently transferred to a channel lacking WRN (control, top) or containing WRN (bottom). Photon-count time courses for the ATTO647N (5ꞌ ends) and KU-JF549i signals from one representative branch (marked with a yellow box) are shown below each kymograph. **h**, Distributions of fluorescence lifetimes of KU and 5ꞌ ends from experiments such as shown in g. Star symbols indicate signals that were still emitting when the DNA tether broke; in these cases, the kymograph duration was taken as the lifetime (underestimated values). Dots indicate signals lost before the end of the kymograph. Crosses denote mean values; horizontal lines indicate medians; error bars, s.d.; n>15.

To determine whether WRN exonuclease activity removes KU from DSBs, we used a KU displacement assay. In this setup, KU was first bound to unlabeled pre-nicked DNA (blue, Fig. 2d) and subsequently incubated with WRN. The reaction was then supplemented with labeled free dsDNA (red, Fig. 2d), serving as a trap to detect displaced KU. We observed that wild type WRN, but not the nuclease-deficient WRN E84A mutant, could displace KU (Fig. 2e, compare lanes 2, 3 and 11, and Supplementary Fig. 2e). BRCA1-BARD1 further enhanced KU displacement by WRN (Fig. 2e, lane 4). KU displacement remained strictly dependent on WRN’s exonuclease activity, even in the presence of BRCA1-BARD1 (Fig. 2e, compare lanes 4 and 12). In agreement with the data above, the KBMs of WRN, particularly the N-terminal KBM, remained essential for KU displacement (Supplementary Fig. 2f). BRCA1-BARD1 together with WRN could not displace yeast Ku from DSB, underlining the specificity of the reaction (Supplementary Fig. 2g). Our data fit with previous observations that BRCA1 and KU physically interact and accumulate at DSBs^30^.

The BRCA1-BARD1-dependent stimulation of long-range DNA end resection by EXO1 or BLM/WRN-DNA2 requires both subunits of the heterodimer^5,6^. In contrast, we found that BRCA1 alone was sufficient to stimulate WRN exonuclease activity at KU-bound DSBs (Supplementary Fig. 2h). Interestingly, BARD1 was found to accumulate at DSBs with slower kinetics than BRCA1^30^, supporting the notion that the initial function of BRCA1 at DSBs might be BARD1 independent. Furthermore, while BRCA1-BARD1 phosphorylation was required to stimulate WRN-DNA2 in long-range resection^6^, BRCA1-BARD1 phosphorylation was dispensable for stimulating KU removal by WRN (Supplementary Fig. 2i,j). Other subunits of the BRCA1-C complex (MRN-CtIP) were likewise dispensable for WRN-dependent KU removal (Supplementary Fig. 2k-m), but only when a pre-existing nick was present in the DNA substrate, as will be shown below. Together, our data demonstrate that WRN exonuclease directly displaces KU from DSBs and that this activity is strongly and specifically promoted by BRCA1.

### WRN exonuclease reduces lifetimes of KU-DNA complexes

Our biochemical data demonstrate that WRN carries out both DNA degradation and KU displacement through its interaction with KU. To finely dissect the coordination of these events, we turned to single-molecule imaging. A 52 bp-long substrate with 1 nt gap and a 5’ Cy5-label was tethered to surface of coverslip using a biotin-streptavidin linkage (Supplementary Fig. 3a). Prior to WRN addition, Cy3-labeled ybbR-KU was added into the microchannel to bind the DNA ends (Supplementary Fig. 3a,b). Raw intensity traces showed a single step loss of Cy3 (ybbR-KU) followed by Cy5 (5’ DNA end) (Supplementary Fig. 3c). In the presence of WRN, the median survival times of KU and of the 5’ DNA end were 270.40 sec (Confidence Interval (CI) [208.0, 312.0]) and 1003.6 sec (CI [889.2, 1180.4]), respectively, showing that KU was clearly removed prior the completion of 3’-5’ DNA degradation mediated by WRN exonuclease activity (Fig. 2f). In the absence of KU, there was marked decrease in the WRN exonuclease activity, with ∼ 80 % of molecules having the 5’ Cy5 label intact after 2000 sec of imaging (Fig. 2f). In the absence of WRN, KU remained stably associated with the DNA for long periods (Supplementary Fig. 3d).

To directly visualize and quantify WRN activity, we also employed dual-trap optical tweezers combined with confocal fluorescence microscopy. We designed a 22.1 kbp-long dsDNA substrate containing four 60 bp-long branches, enabling optical-tweezers-based assays of DNA processing activities that rely on the presence of free DNA ends^31^. Each branch terminated in a blunt DNA end, which mimics a DSB, and contained a 1 nt gap located 31 bp away from the 5’-terminated strand, which is labelled with ATTO647N (Supplementary Fig. 3e). This 1 nt gap mimics the endonucleolytic incision produced by MRN-CtIP and serves as a loading site for WRN. Under continuous low-power excitation, the fluorescence lifetime of the ATTO647 fluorophore (red signal) located at the 5’-DNA end persisted for several minutes (252 ± 26 sec, mean ± SEM). In contrast, upon introduction of the DNA into a channel containing WRN, the fluorescent signal from the DNA branches disappeared on much shorter timescales (27 ± 4 sec) (Supplementary Fig. 3f,g). This loss reflects WRN recognition of the nick followed by degradation of the 5’ strand via its 3’-5’ exonuclease activity. To investigate WRN activity at KU-blocked ends, the four-branch DNA substrate was transiently introduced into a channel containing labeled KU (KU-JF549i) and subsequently transferred into a channel containing WRN (Fig. 2g and Supplementary Fig. 3e). Simultaneous visualization of the DNA and KU fluorescent signals allowed direct detection of both DNA degradation and KU displacement by WRN. Consistent with biochemical and single molecule imaging data, the presence of KU markedly stimulated WRN activity: KU was rapidly displaced from DNA ends upon entry into the WRN-containing channel, whereas in the absence of WRN, KU displayed a much longer lifetime (lifetime, 559 ± 69 sec) (Fig. 2h). Three distinct behaviors were observed (Supplementary Fig. 3e,h,i). In some cases, the KU and DNA signals disappeared simultaneously (type I events, Fig. 2h and Supplementary Fig. 3e,h,i, lifetime 53 ± 15 sec), consistent with concurrent KU removal and DNA degradation. In other cases, the KU signal persisted after loss of the DNA signal (type II events, Supplementary Fig. 3e,h,i), suggesting that KU either remained associated with the branch despite DNA degradation, or multiple KU molecules were loaded. Finally, we observed events in which KU was removed while the DNA signal remained detectable (type III event, Supplementary Fig. 3e,h,i), indicating that KU displacement by WRN does not necessarily lead to complete DNA degradation.

### WRN exonuclease removes KU from DSBs independently from its helicase domain

We showed above that KU-displacement from pre-nicked DSBs required WRN exonuclease activity. In contrast, disruption of the WRN helicase active site (K577M), or substitution of ATP with the non-hydrolysable analog ATP-γ-S, had no effect on WRN exonuclease activity at KU-blocked ends, indicating that WRN’s motor activity is dispensable for this process (Supplementary Fig. 1o and Supplementary Fig. 4a). WRN helicase activity was similarly dispensable when BRCA1-BARD1 were present (Fig. 3a). Previously, we observed that BRCA1-BARD1 stimulated both the rate and processivity of DNA unwinding by WRN^6^. However, this motor activity of WRN did not affect KU displacement (Fig. 3b), demonstrating a specific requirement for WRN exonuclease activity, and dispensability of WRN helicase activity in KU removal.

**Figure 3.**
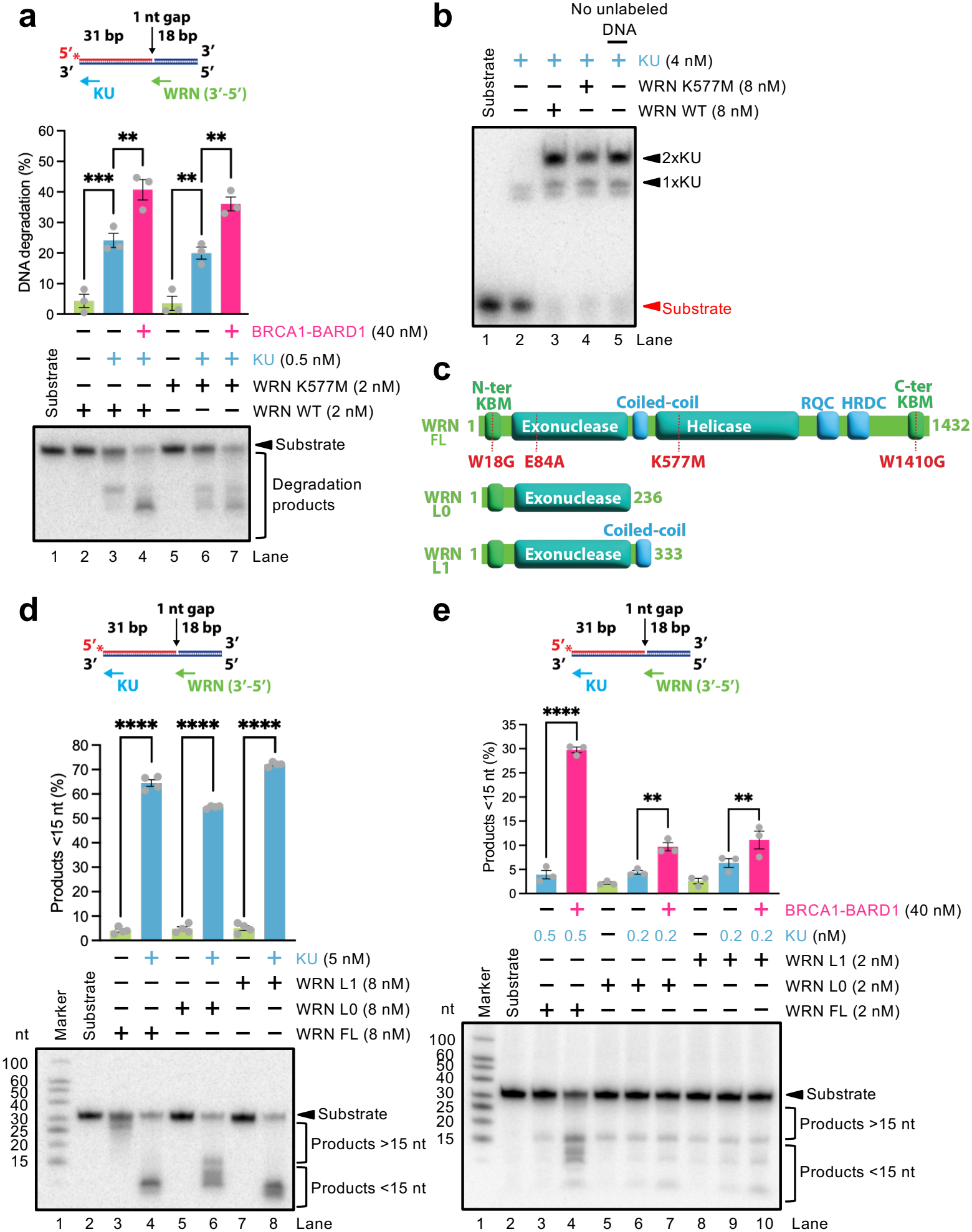
WRN exonuclease removes KU from DSBs independently from its helicase domain. **a**, Exonuclease assays with WRN wild type (WT) or helicase-dead (K577M), in the absence or presence of KU and BRCA1-BARD1, on a 1 nt gap DNA substrate. Top, a schematic of the substrate. Red asterisk (*) represents the position of the radioactive label. Middle, quantitation of DNA degradation. Averages shown; error bars, SEM; n=3. (**) *P*=0.0015 (for lanes 3 vs. 4) or *P*=0.0016 (for lanes 5 vs. 6) or *P*=0.002 (for lanes 6 vs. 7), (***) *P*=0.0002, ordinary one-way ANOVA followed by Sidak multiple t-test. Bottom, a representative assay. **b**, KU displacement assays in the absence or presence of WRN wild type (WT) or helicase-dead (K577M), on a 1 nt gap DNA substrate. A representative assay is shown. **c**, Cartoons of the primary structure of WRN full-length (FL), WRN L0 and L1 fragments. **d**, Exonuclease assays with WRN full-length (FL) or L0 or L1 fragments, in the absence or presence of KU, on a 1 nt gap DNA substrate. Top, a schematic of the substrate. Red asterisk (*) represents the position of the radioactive label. Middle, quantitation of DNA degradation products <15 nt. Averages shown; error bars, SEM; n=4. (****) *P*<0.0001, ordinary one-way ANOVA followed by Sidak multiple t-test. Bottom, a representative assay. **e**, Exonuclease assays with WRN full-length (FL) or L0 or L1 fragments and KU, in the absence or presence of BRCA1-BARD1, on a 1 nt gap DNA substrate. Top, a schematic of the substrate. Red asterisk (*) represents the position of the radioactive label. Middle, quantitation of DNA degradation products <15 nt. Averages shown; error bars, SEM; n=3. (**) *P*=0.0023 (for lanes 6 vs. 7) or *P*=0.0056 (for lanes 9 vs. 10), (****) *P*<0.0001, ordinary one-way ANOVA followed by Sidak multiple t-test. Bottom, a representative assay.

We next used WRN truncations lacking large portions of the C-terminal region (Fig. 3c and Supplementary Fig. 4b). Using our exonuclease assay, we observed that WRN L1 (1-333) was indistinguishable from full length WRN (1-1432), while the exonuclease activity of even shorter WRN L0 (1-236) was weaker, but still clearly stimulated by KU (Fig. 3d). Previously, the coiled-coil region present in WRN L1 but absent in WRN L0 was shown to promote WRN oligomerization, and exhibit enhanced nuclease activity^26^, in agreement with our data. Therefore, the N-terminal WRN domain seems to operate in KU removal as an independent functional module separated from its helicase domain. However, only the full-length protein was efficiently stimulated by BRCA1-BARD1 (Fig. 3e and Supplementary Fig. 4c). This observation agrees with our previous observations that the central and C-terminal regions of WRN are responsible for physical interaction with BRCA1-BARD1^6^. In accord, WRN L0 (1-236) and WRN L1 (1-333) failed to interact with BRCA1-BARD1 in contrast to the full-length protein (Supplementary Fig. 4d).

### WRN with BRCA1-BARD1 displace KU-DNA-PKcs downstream of DNA incision by MRN-pCtIP

In cells, the KU heterodimer binds broken DNA within seconds and rapidly recruits DNA-PKcs^11^. Being one of the largest polypeptides in the human proteome (469 kDa), we wondered whether WRN exonuclease is capable to displace the DNA-PK holoenzyme (622 kDa). Recombinant DNA-PKcs was monomeric in solution (Supplementary Fig. 5a, b), and readily super-shifted KU-bound DNA (Supplementary Fig. 5c). Using our WRN exonuclease assays on KU-blocked and pre-nicked DNA, the addition of DNA-PKcs did not impede the KU-dependent stimulation of WRN exonuclease (Fig. 4a), indicating that KU and DNA-PK (KU-DNA-PKcs) are displaced equally well.

**Figure 4.**
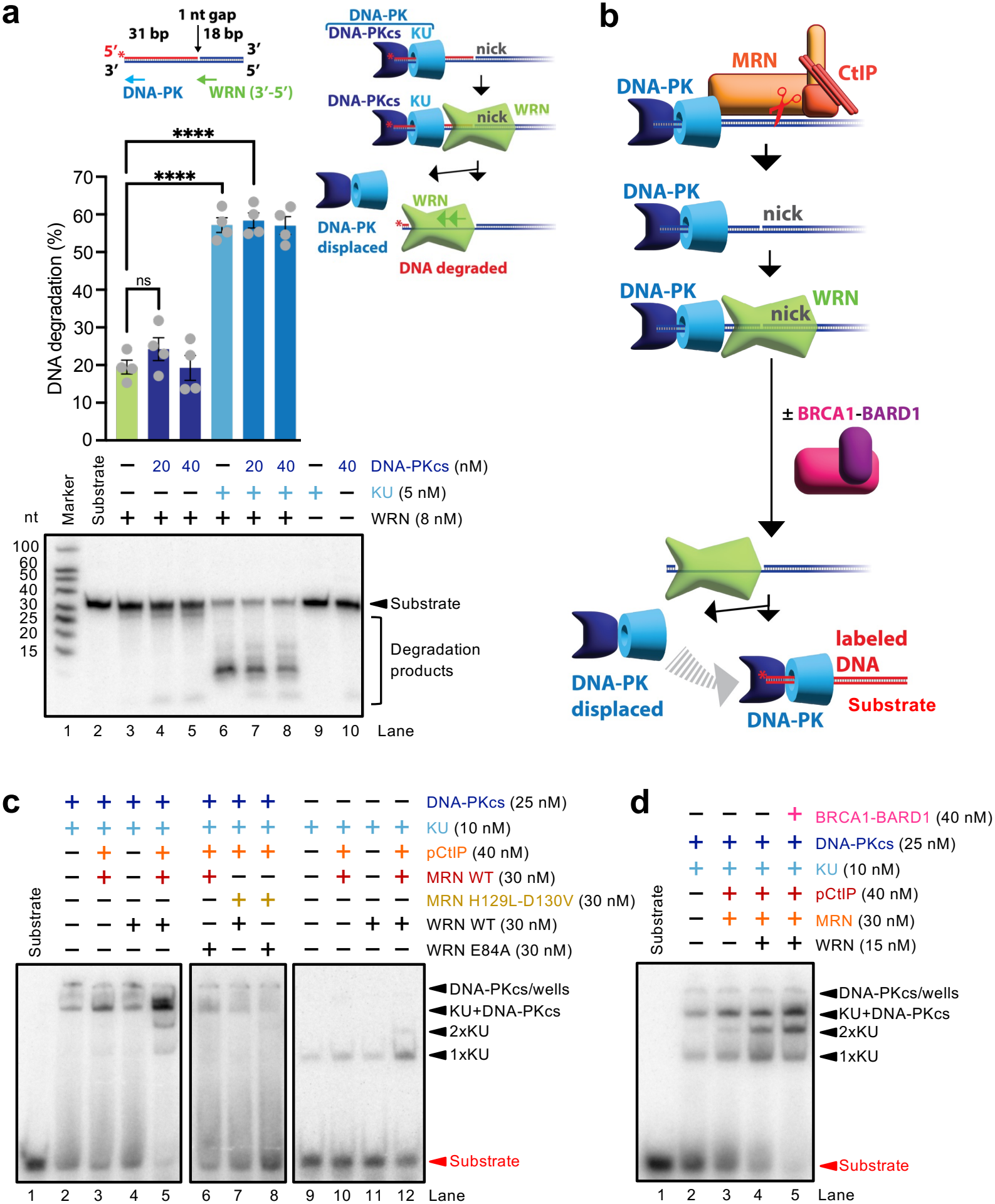
WRN with BRCA1-BARD1 displace KU-DNA-PKcs downstream of DNA incision by MRN-pCtIP. **a**, Exonuclease assays with WRN, in the absence or presence of the KU and DNA-PKcs, on a 1 nt gap DNA substrate. Top, a schematic of the assay. Red asterisk (*) represents the position of the radioactive label. Middle, quantitation of DNA degradation. Averages shown; error bars, SEM; n=4. (ns) *P*=0.41 (not significant), (****) *P*<0.0001, ordinary one-way ANOVA followed by Sidak multiple t-test. Bottom, a representative assay. **b**, Schematic of the DNA-PK displacement assays performed with MRN-pCtIP, in the absence or presence of WRN and BRCA1-BARD1 (see Methods for details). **c**, DNA-PK displacement assays in the absence or presence of MRN wild type (WT) or nuclease-dead (H129L-D130V), pCtIP and WRN wild type (WT) or exonuclease-dead (E84A), on a 197 bp-long DNA substrate. A representative assay is shown. **d**, DNA-PK displacement assays in the absence or presence of MRN-pCtIP, WRN and BRCA1-BARD1, on a 197 bp-long DNA substrate. A representative assay is shown.

Previously, Paull and colleagues reported that DNA-PKcs stimulated the endonuclease activity of MRN in conjunction with phosphorylated CtIP (pCtIP) on KU-blocked DSBs^3^. We could recapitulate this enhancement, both without and with DNA-PKcs catalytic inhibitor M3814 (Supplementary Fig. 5d,e), which prevents KU phosphorylation and its sliding along DNA, as reported^3,32^. Using a 197 bp-long dsDNA, we observed that MRN-pCtIP incised DNA blocked with DNA-PK quite efficiently (40%, Supplementary Fig. 5d). To determine how efficiently MRN-pCtIP displace DNA-PK, we performed our displacement assay, using unlabeled DNA pre-bound with DNA-PK, and labeled dsDNA as a sink (Fig. 4b). We observed that MRN-pCtIP only marginally increased the amount of displaced DNA-PK bound by the sink (Fig. 4c, compare lanes 2 and 3, and Supplementary Fig. 5f), despite efficient DNA incision of the same substrate (compare with Supplementary Fig. 5g-i). WRN had no effect on DNA-PK displacement on the DNA substrate that was not pre-nicked, as expected (Fig. 4c, lane 4, and Supplementary Fig. 5f). However, when MRN-pCtIP and WRN were combined, the amount of displaced DNA-PK increased notably (Fig. 4c, lane 5, and Supplementary Fig. 5f). We note that our assays distinguish one or two KU molecules bound to the DNA sink from the DNA-PK holoenzyme, so we can conclude that the entire DNA-PK complex was displaced (Fig. 4c and Supplementary Fig. 5f).

We observed that the DNA-PK displacement from DNA without an incision in the 5’ strand required intact nuclease active sites of both MRE11 and WRN. Disruption of the MRN nuclease active site (H129L-D130V), or of the WRN exonuclease activity (E84A), disabled DNA-PK displacement (Fig. 4c, lanes 6-8, and Supplementary Fig. 5j). Without DNA-PKcs, the removal of KU was negligible (Fig. 4c, lanes 9-12), because the DNA incision by MRN-CtIP was inefficient (see also Supplementary Fig. 5d). These data could be recapitulated in nuclease assays with 5’-labeled DNA (Supplementary Fig. 5g-i). As BRCA1-BARD1 promoted KU removal by WRN on pre-nicked DNA, we tested its activity to promote the entire pathway in conjunction with MRN-pCtIP. Using limiting WRN concentration, we observed a notable stimulation of DNA-PK displacement when BRCA1-BARD1 were present (Fig. 4b,d). We note that BRCA1 was previously found to interact with DNA-PKcs^33^.

In summary, we reconstituted a pathway for KU-DNA-PKcs removal from DSBs (Fig. 4b). In the first step, MRN-pCtIP endonucleolytically incise the 5’ terminated DNA strand on the internal side of DNA-PK. Subsequently, the MRE11 3’-5’ exonuclease activity is capable, but inefficient to displace DNA-PK^3,4^. WRN exonuclease activity, independently of its helicase function and stimulated by BRCA1-BARD1, acts downstream of MRN-pCtIP to efficiently remove the DNA-PK holoenzyme from DSBs. The concerted nuclease activities thus channel DSB repair away from NHEJ towards DNA end resection and HR pathways.

### Mitotic DNA synthesis depends on DNA-PK and WRN-KU interaction

Mitotic DNA synthesis (MiDAS) occurs at genomic loci that failed to complete replication in S phase in response to replication stress. Although multiple processes were shown to explain MiDAS, it is thought to represent the repair of broken or collapsed replication forks^34^. These events may result in single-ended DSBs, necessitating the end-resection driven BIR pathway^35^. Because single-ended DSBs are likely bound by KU or DNA-PK^18^, we used MiDAS as a cellular readout to test how components of the pathway identified in this study affect their repair. Previously, it was described that MRN, BRCA1-BARD1, CtIP, as well as the both WRN helicase and exonuclease activities support MiDAS, while BLM or EXO1-dependent DNA end resection pathways were found dispensable^35^. Using an established setup of mild replication stress, followed by EdU incorporation in early mitosis in U2OS cells^35^, we observed that both KU70 and KU80 proteins are needed for MiDAS. Significant reduction in MiDAS was observed both when depleting KU70 or KU80 by siRNA, or when using KU inhibitor STL127705 (Fig. 5a-d and Supplementary Fig. 6a-c)^36^. Likewise, inhibition of the catalytic activity of DNA-PKcs (DNA-PKi), which is thought to limit KU sliding at DSBs, strongly reduced MiDAS (Fig. 5e-g and Supplementary Fig. 6d). Interestingly, DNA-PK is therefore not an inhibitor of MiDAS, but a factor supporting it. These data agree with our biochemical observations showing that DNA-PK directly promotes the concerted nuclease activities of MRN and WRN in conjunction with BRCA1-BARD1 and CtIP (Fig. 1-4), leading to a more efficient formation of 3’ overhangs necessary for strand invasion and HR (Fig. 1h).

**Figure 5.**
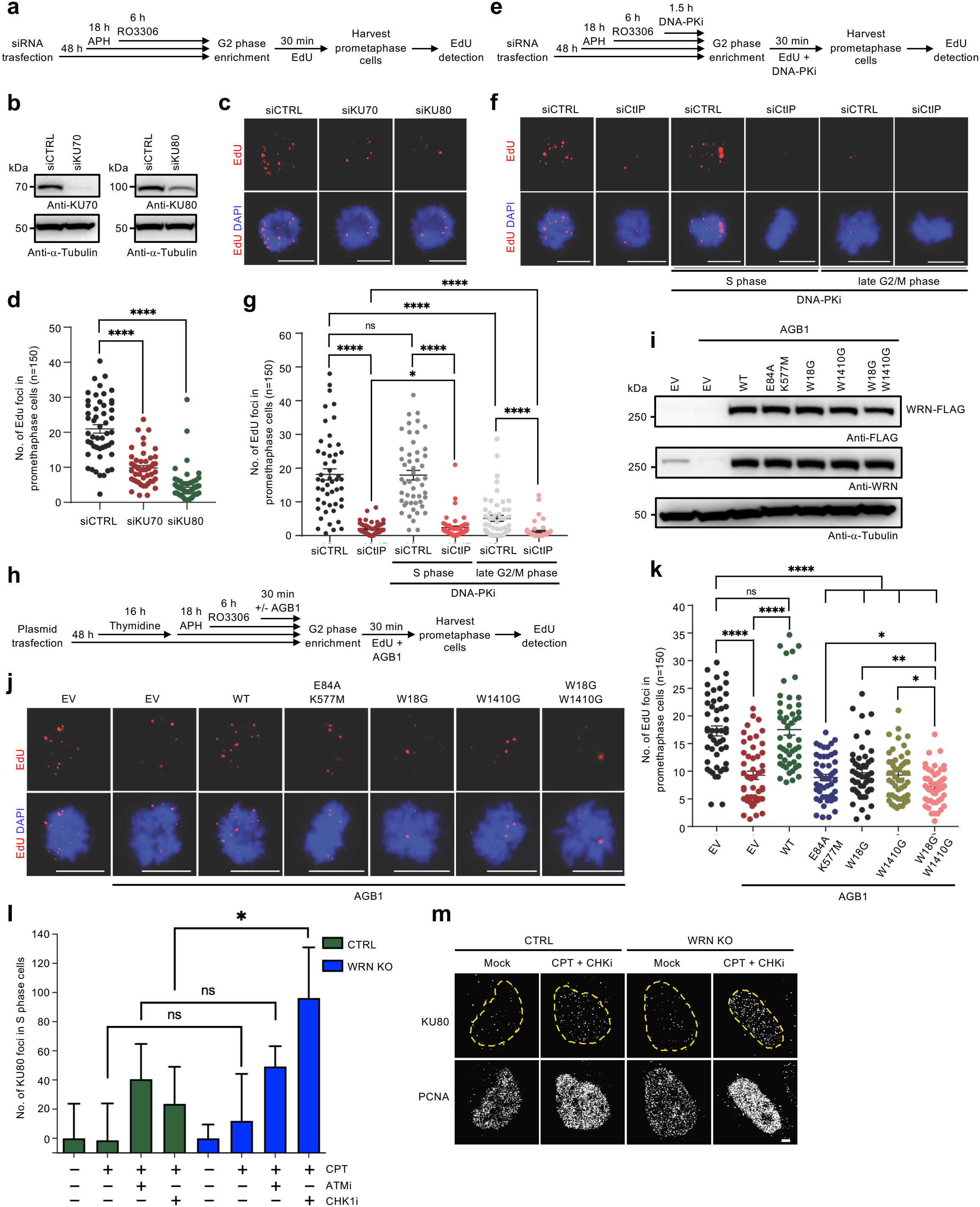
DNA-PK and WRN-KU interaction control mitotic DNA synthesis and KU removal from seDSBs. **a,** Experimental workflow for analyzing MiDAS in U2OS cells following APH treatment in S-phase and depletion of target proteins by siRNAs. Each experiment was repeated independently at least three times with similar results. **b,** Western blot analysis of KU70 or KU80 expression in U2OS cells. Tubulin was used as a loading control. **c,** Representative immunofluorescence images of prometaphase U2OS cells. In all cases, ongoing MiDAS was labeled using EdU (red), and DNA was stained with DAPI (blue). Scalebars, 10 μm. **d,** Quantitation of EdU foci in prometaphase U2OS cells. Mean shown; error bars, SEM; n=150 (50 cells were analyzed in each condition in each replicate). (****) *P*<0.0001, two-tailed non-parametric Mann-Whitney test. **e,** Experimental workflow for analyzing MiDAS in U2OS cells following APH treatment in S-phase and depletion of target proteins by siRNAs, with or without combination of DNA-PK inhibitor Nedisertib (DNA-PKi). Each experiment was repeated independently at least three times with similar results. **f,** Representative immunofluorescence images of prometaphase U2OS cells. In all cases, ongoing MiDAS was labeled using EdU (red), and DNA was stained with DAPI (blue). Scalebars, 10 μm. **g,** Quantitation of EdU foci in prometaphase U2OS cells. Mean shown; error bars, SEM; n=150 (50 cells were analyzed in each condition in each replicate). (ns) *P*=0.96 (not significant), (*) *P*=0.67, (****) *P*<0.0001, two-tailed non-parametric Mann–Whitney test. **h,** Experimental workflow for analyzing MiDAS in HCT116 WRN-BdTAG cells following APH treatment in S-phase and degradation of WRN with AGB1 treatment at late G2 phase/early M phase. This batch of cells was also subjected to transfection with plasmids expressing wild type (WT) or mutant WRN. **i,** Western blot analysis of endogenous WRN or FLAG-tagged WRN variant expression in HCT116 WRN-BdTAG cells after AGB1 treatment and plasmid transfection. Tubulin was used as a loading control. EV, empty vector. **j,** Representative immunofluorescence images of prometaphase HCT116 WRN-BdTAG cells. In all cases, ongoing MiDAS was labeled using EdU (red), and DNA was stained with DAPI (blue). Scalebars, 10 μm. EV, empty vector. **k,** Quantitation of EdU foci in prometaphase HCT116 WRN-BdTAG cells. Mean shown; error bars, SEM; n=150 (50 cells were analyzed in each condition in each replicate). (ns) *P*=0.81 (not significant), (*) *P*=0.039 (WRN E84A-K577M vs. WRN W18G-W1410G), (*) *P*=0.013 (WRN W1410G vs. WRN W18G-W1410G), (**) *P*=0.0074, (****) *P*<0.0001, two-tailed non-parametric Mann–Whitney test. EV, empty vector. **l**, WRN protein promotes KU removal from single-ended DSBs. Quantification of KU foci in U2OS CTRL or WRN KO cells treated for 2 h with 0.2% DMSO (mock), 10 nM CHK1i or 10 µM ATMi and, when indicated, with 1 µM CPT during the last hour of incubation. KU80 foci were quantified in PCNA positive cells and normalized to the average of KU foci detected in the untreated condition. Mean shown; error bars, SD; n=4 (CTRL) and n=3 (WRN KO), respectively. (ns) *P*>0.05 (not significant), (*) *P*=0.05. **m**, Representative images of KU80 foci in PCNA positive cells. Scale bar, 2 µm.

The displacement of KU (or DNA-PK) in our biochemical setup is dependent on the direct physical interaction between WRN and KU mediated by WRN’s KBMs (Supplementary Fig. 2f)^22,23^. Correspondingly, degron-driven depletion of WRN protein in HCT116 cells reduced MiDAS, which could be rescued by expressing wild type WRN, but not WRN variants mutated in either KBM, despite similar expression levels (Fig. 5h-k). Therefore, the WRN KBM motifs are needed for DNA end resection preceding MiDAS, in agreement with the need to displace DNA-PK prior to homology-based BIR repair.

### WRN promotes KU removal from single-ended DSBs

Previously, KU eviction from single-ended DSBs induced in S-phase was only partly dependent on MRE11 3’-5’ exonuclease activity^4^, suggesting that another exonuclease with a similar polarity, such as WRN, could fulfil this function. Using U2OS wild type or WRN knock out (KO) cells treated with CPT, we first identified S-phase cells using PCNA staining (Supplementary Fig. 6e). Under these conditions, CPT induced RPA32 S4/S8 phosphorylation in a DNA-PKcs-dependent manner (Supplementary Fig. 6f), supporting the notion that an active DNA-PK complex assembles at CPT-induced seDSBs^18^. In contrast to DSBs induced by IR (Supplementary Fig. 6e), no significant KU foci accumulation was observed in response to CPT in the CTRL condition, supporting that the DNA-PK complex is readily removed from seDSBs (Fig. 5l,m). In contrast, when ATM was inhibited by KU-55933 (ATMi), an accumulation of KU foci was observed in response to CPT (Fig. 5l,m), in agreement with ATM stimulating the function of the MRN-CtIP complex in initiating end resection required for KU removal^4^. Compared to CTRL cells, the number of KU foci was increased upon WRN KO, albeit in a non-significant manner (Fig. 5l,m). We reasoned that combining CPT with a specific inhibitor of the CHK1 kinase, Prexasertib (CHK1i), would allow more origins to fire and to collide with trapped TOP1 cleavage complexes, resulting in more seDSBs, and increasing the sensitivity of this assay. In agreement, inhibition of CHK1 increased DNA damage in response to CPT (S824 pKAP1, Supplementary Fig. 6f, see pS296 CHK1 as readout of CHK1i efficacy) and KU foci formation in CTRL cells (Fig. 5l,m). Importantly, an active DNA-PK complex also assembled on the seDSBs generated by CPT+CHK1i, as shown by the increased DNA-PK-dependent S4/S8 RPA32 phosphorylation observed in this condition as compared to CPT only (Supplementary Fig. 6f). Strikingly, under these conditions, the number of KU foci was significantly increased in WRN KO cells as compared to CTRL cells. Altogether, these results support that WRN contributes to KU removal from seDSBs induced by CPT in S-phase cells.

### WRN ancestral forms existed as two separate polypeptides

Our data suggest that the two enzymatic activities of WRN operate sequentially during the repair of DNA-PK blocked DSBs. We show that WRN exonuclease activity is required for the initial displacement of DNA-PK in conjunction with MRN-pCtIP (Fig. 1-5), whereas WRN helicase activity functions downstream during long-range resection in concert with DNA2^6,37^. In both cases, the isolated WRN nuclease or helicase domains are sufficient to support the basal reaction. The sequential engagement of WRN catalytic activities and hence the modular nature of WRN is supported by evolutionary analysis (Fig. 6a). In tunicates, lancelets, some insects and green plants, the two WRN activities are encoded by separate exonuclease and helicase proteins, and the fusion of the exonuclease and helicase domains is only restricted to vertebrates. This phylogenetic distribution strongly suggests that the fusion of WRN activities represents a vertebrate-specific innovation rather than an ancestral feature. Notably, the N-terminal KBM is conserved across all examined eukaryotic lineages, irrespective of whether the exonuclease and helicase domains are fused or not (Fig. 6a). In all cases, the KBM maps to the extreme N-terminus of the exonuclease-containing protein indicating that KU interaction is an ancestral feature of the WRN nuclease module. While the N-terminal KBM is broadly conserved across eukaryotes, a second KBM at the C-terminus of the WRN helicase module is observed specifically in chordates (tunicate, lancelet and vertebrates), suggesting that dual KU-binding capacity is a chordate-enriched feature rather than a general requirement for WRN function. This conservation supports a model in which KU-mediated recruitment of the nuclease preceded and is independent of the vertebrate-specific fusion of WRN enzymatic domains. The fusion of the ancestral WRN exonuclease and helicase domains into a single polypeptide in vertebrates may serve to coordinate the early and late resection steps. This likely serves to make the DSB repair more efficient or subject to regulatory control mechanisms, such as by the BRCA1-BARD1 heterodimer^5,6^.

**Figure 6.**
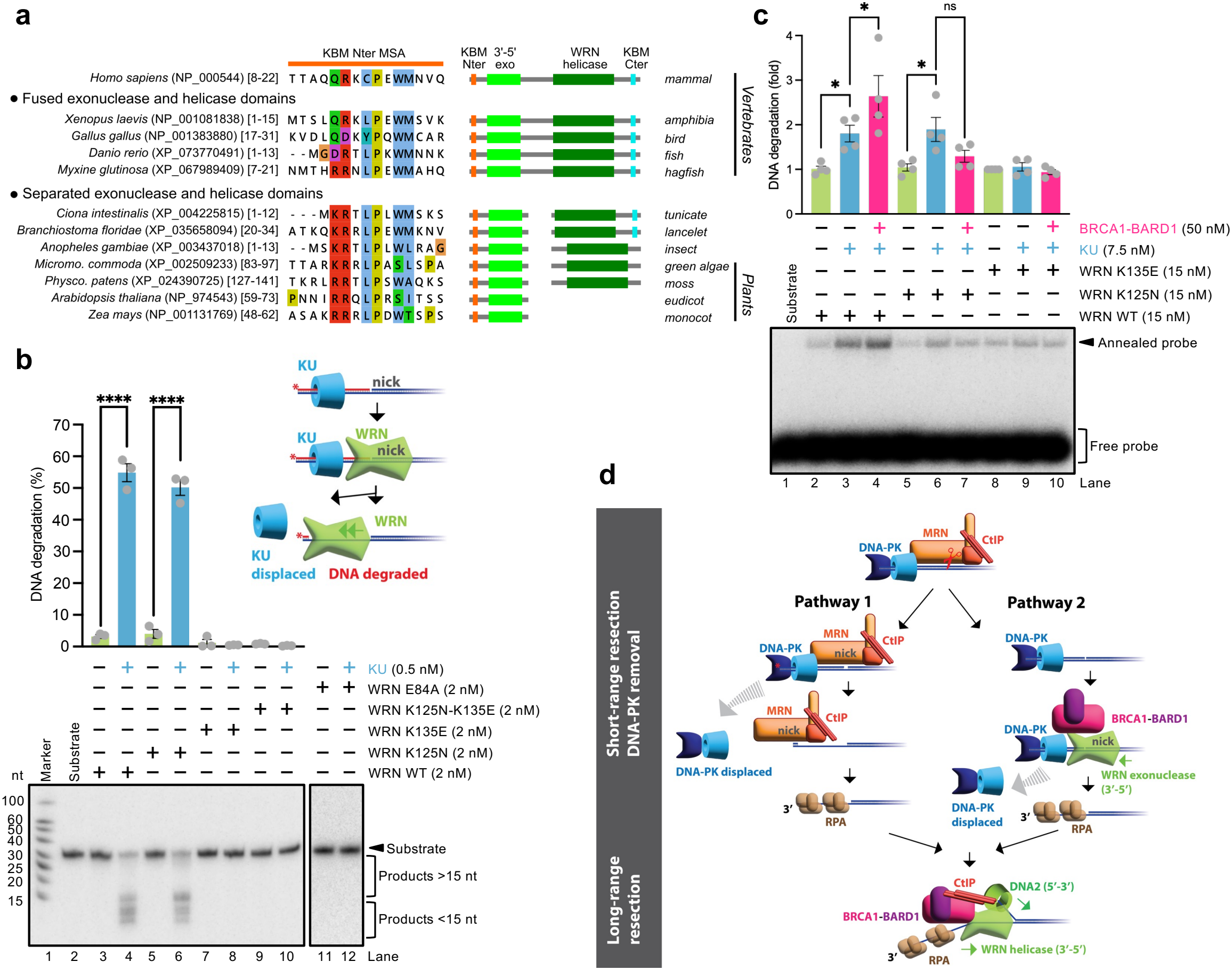
Werner syndrome point mutants exhibit defects in KU removal. **a**, Evolutionary conservation of the KBM motif and exonuclease-helicase domain organization in WRN-like proteins. Left, multiple sequence alignment (MSA) of the N-terminal KBM from representative eukaryotic species is represented using Jalview. Species are grouped according to the organization of the catalytic domains with fused exonuclease and helicase domains (upper panel, vertebrates) versus separated exonuclease and helicase domain proteins (lower panel, tunicates, invertebrates, and plants). Middle, protein schematics depicting the relative organization of the N-terminal KBM (orange), the 3′-5′ exonuclease domain (light green), the helicase domain (dark green), and the C-terminal KBM (cyan). Right, taxonomic groups. The conservation of the N-terminal KBM sequence is maintained across both architectures highlighting functional preservation despite divergent domain organization. The separated helicase proteins from *Micromonas commoda* (XP_002500603.1), *Physcomitrium patens* (XP_024391770.1) and *Anopheles gambiae* (XP_061504681.1) were validated as the most probable ortholog of WRN helicase using a reciprocal BLAST approach. **b**, Exonuclease assays with WRN wild type (WT) or Werner syndrome mutants (K125N, K135E or K125N-K135E) or nuclease-dead WRN (E84A), in the absence or presence of KU, on a 1 nt gap DNA substrate. Top, a schematic of the assay. Red asterisk (*) represents the position of the radioactive label. Middle, quantitation of DNA degradation. Averages shown; error bars, SEM; n=3. (****) *P*<0.0001, ordinary one-way ANOVA followed by Sidak multiple t-test. Bottom, a representative assay. **c**, Hot annealing assays with WRN wild type (WT) or Werner syndrome mutants (K125N or K135E), in the absence or presence of KU, on a nicked 1.5 kbp-long DNA substrate. Top, quantitation of DNA degradation normalized to WRN WT alone (lane 2). Averages shown; error bars, SEM; n=4. (ns) *P*=0.16 (not significant), (*) *P*=0.037 (for lanes 2 vs. 3) or *P*=0.026 (for lanes 3 vs. 4) or *P*=0.023 (for lanes 5 vs. 6), ordinary one-way ANOVA followed by Sidak multiple t-test. Bottom, a representative assay. **d**, Model for DNA-PK removal from DNA ends by the MRN and BRCA1-WRN-exonuclease axis (see text for details).

### Werner syndrome point mutants exhibit defects in KU removal

WRN mutations associate with Werner syndrome (WS), one of the most prominent examples of progeria in humans^19–21^. Although most WS-associated mutations are truncations that are little informative about the underlying mechanism, limited number of identified point mutations map to both WRN exonuclease and helicase domains^21^. Therefore, it is believed that the anti-aging function of WRN involves both enzymatic activities. Two point mutations were reported within the exonuclease domain, K125N and K135E, which target a conserved stretch of residues near the WRN nuclease active site^21^. These mutations were predicted to affect protein stability without influencing WRN exonuclease activity^21^. We prepared both mutants individually and combined (Supplementary Fig. 7a) and subjected them to biochemical analysis. The mutations did not impact protein stability in our expression system nor the helicase function of WRN (Supplementary Fig. 7b). The WRN K135E mutant had a notably attenuated nuclease activity and exhibited altered DNA cleavage pattern on a DNA substrate without KU (Supplementary Fig. 7c,d), in accord with K135 locating close to the exonuclease active site^27^. WRN K135E failed to be stimulated by KU and behaved similarly to the canonical nuclease-deficient WRN E84A mutant (Fig. 6b). In contrast, the nuclease activity WRN K125N *per se* was only minimally impaired (Supplementary Fig. 7c), and was stimulated by KU almost equally as well as WRN WT (Fig. 6b). K125 is surface exposed^27^, and its nuclease activity in conjunction with KU was refractory to stimulation by BRCA1-BARD1 (Fig. 6c).

## Discussion

DNA-PK is an essential DSB-binding complex involved in NHEJ^32,38^. Given its rapid recruitment to sites of DNA damage^11^, DNA-PK must be removed from DNA ends that are unsuitable for NHEJ. This may be particularly relevant for the repair of single-ended DSBs or reversed replication forks. Here, we reconstituted a multi-enzymatic pathway that efficiently removes DNA-PK from DNA ends. Consistent with previous findings^17,39,40^, we show that the MRN complex, together with CtIP, cleaves the 5’-terminated DNA strand on the end-distal side of DNA-PK through a specific interaction between DNA-PKcs and MRN-CtIP. Although the 3’-5’ exonuclease activity of MRE11 could subsequently displace KU, it may not be sufficient on its own^4^ (Fig. 6d). We demonstrate here that the WRN exonuclease, which shares the same 3’-5’ polarity as MRE11, acts downstream of MRN and pCtIP to remove DNA-PK (Fig. 6d). The WRN exonuclease is highly specialized for KU removal, as indicated by the conserved KU-binding motifs within WRN which are necessary for this process. Moreover, we find that the BRCA1-BARD1 complex further enhances WRN exonuclease activity to displace DNA-PK. Thus, BRCA1-BARD1 redirects initial NHEJ intermediates toward resection-dependent HR, providing mechanistic insights into how BRCA1-BARD1 regulates DSB repair pathway choice.

In cells, KU was found to bind DSBs within seconds^11^. WRN exonuclease activity and the integrity of its KU-binding motifs is necessary for the repair of structures arising upon drug-induced replication stress^41^. These structures may represent collapsed forks, or reversed forks that could accumulate DNA-PK at their apex. These pathological intermediates may need WRN exonuclease for KU/DNA-PK displacement to allow replication fork restart^28^. Similarly, we demonstrate that WRN removes KU in CPT-treated S-phase cells. Likewise, WRN exonuclease activity and its KU-binding motifs are necessary for MiDAS, which likely represents BIR-based repair of single-ended breaks at M-phase^34^.

A role for WRN exonuclease in MiDAS might reflect its function at telomeres, as MiDAS occurs at chromosome ends, although it is not restricted to these loci^35^. WS is caused by mutations inactivating either its nuclease or helicase activity, suggesting that both WRN enzymatic functions are important to prevent telomere shortening and accelerated aging^20,21^. We show that two WS-linked point mutants in the WRN exonuclease domain result in a defect in KU removal or abrogate the stimulatory effect of BRCA1-BARD1 in this process. Together, we propose that WRN acts during a subset of DSB repair events by HR, and its nuclease and helicase functions are engaged sequentially. First, as demonstrated here, the exonuclease activity of WRN clears DNA-PK from DNA ends, in conjunction with the BRCA1-C complex (MRN, CtIP, BRCA1). Subsequently, as shown previously, the helicase activity of WRN together with the DNA2 nuclease performs long-range resection, again stimulated by the BRCA1-C complex^5,6^. The sequential engagement of WRN enzymatic activities in DSB repair is supported by evolutionary analysis showing that ancient WRN forms existed as separate polypeptides. Considering that both WRN activities are necessary to prevent WS, and our data showing that two WS-linked point mutants in WRN exonuclease domain are impaired in DNA-PK displacement from DNA ends, the identified mechanism may explain WRN’s anti-aging function.

## Methods

### Cloning, expression and purification of recombinant proteins

Full-length wild type WRN, as well as its variants (exonuclease-dead WRN E84A, helicase-dead WRN K577M, N-terminal KBM-mutated WRN W18G, C-terminal KBM-mutated WRN W1410G, N- and C-terminal KBMs-mutated WRN W18G-W1410G, Werner syndrome K125N, Werner syndrome K135E or Werner syndrome K125N-K135E), were expressed in *Spodoptera frugiperda* 9 (*Sf*9) insect cells using the pFB-1xMBP-WRN-10xHis construct and its derivatives. QuikChange II-XL site-directed mutagenesis kit (Agilent Technologies) was used to generate the indicated point mutations with the primers listed in Supplementary Table 1. Purification was carried out by affinity chromatography exploiting the maltose-binding protein (MBP)-tag at the N-terminus and the 10xHis-tag at the C-terminus^37^. WRN fragments (L0 and L1) were expressed in *E. coli* bacteria cells using the pET11a-6xHis-WRN construct and purified using Ni-NTA agarose affinity column (Qiagen) and Resource Q anion exchange chromatography column (Cytiva)^27^. Human KU (hKU70-80) complex was expressed in *Spodoptera frugiperda* 21 (*Sf*21) insect cells using a Multibac vector with a 10xHis-tag and a TEV site on the N-terminus of the KU80 subunit and purified by Ni-NTA agarose affinity column (Qiagen), followed by Resource Q anion exchange chromatography column (Cytiva)^42^. Human ybbR-KU complex was expressed in *Sf*9 insect cells using a Multibac vector with a 10xHis-ybbR-tag and a TEV site on the N-terminus of the KU80 subunit and purified following the same procedure described above for the human KU complex lacking the ybbR tag. Yeast Ku (yKu70-80) complex was expressed in *Sf*9 insect cells using the pFB-1xMBP-Ku70-10xHis and pFB-Ku80-1xFLAG plasmids and purified by amylose affinity resin (New England Biolabs) and M2 anti-FLAG affinity resin (Sigma)^43^. DNA-PKcs was expressed in hamster V3 cells using a V3 stable integrant clone 3xFLAG-Halo-TEV-DNA-PKcs and purified by M2 anti-FLAG affinity resin (Sigma) and HiTrap Heparin HP column (Cytiva)^44^. *E. coli* ExoIII was purchased from New England Biolabs. Human DNA2 was expressed in *Sf*9 insect cells using the pFB-6xHis-hDNA2co-1xFLAG plasmid and purified by affinity chromatography taking advantage of the N-terminal His-tag and the C-terminal FLAG-tag^37^. RPA was expressed in *Sf*9 insect cells using the pFB-RPA1, pFB-RPA2 and pFB-6xHis-RPA3 constructs and purified by Ni-NTA affinity resin (Qiagen), followed by HiTrap Blue HP column, HiTrap Desalting column, HiTrap Heparin column and HiTrap Q column (all Cytiva)^6^. The BRCA1-BARD1 complex and BRCA1 on its own were expressed in *Sf*9 insect cells using the pFB-2xMBP-BRCA1co-10xHis and pFB-BARD1co-1xFLAG constructs and purified by affinity chromatography taking advantage of the N-terminal MBP-tag of the BRCA1 subunit and the C-terminal FLAG-tag of the BARD1 subunit^6^. For the expression of phosphorylated BRCA1-BARD1 (pBRCA1-pBARD1), *Sf*9 cells were treated with 50 nM Okadaic acid (APExBIO) to preserve the phosphorylated state of the proteins. For the expression of de-phosphorylated BRCA1-BARD1 (λBRCA1-λBARD1), the complex was incubated with λ phosphatase at room temperature (RT) for 30 min during purification, along with a matched control that was similarly incubated but without λ phosphatase^6^. Wild type MRN (MRE11-RAD50-NBS1) complex, together with its nuclease-dead MRE11 H129L-D130V-RAD50-NBS1 variant, was expressed in *Sf*9 insect cells using the pFB-MRE11-6xHis, pFB-RAD50co-1xFLAG and pFB-NBS1co constructs and purified using the His-tag and FLAG-tag at the C-termini of MRE11 and RAD50, respectively^17^. QuikChange II-XL site-directed mutagenesis kit (Agilent Technologies) was used to generate the indicated point mutations with the primers listed in Supplementary Table 1. CtIP was expressed in *Sf*9 insect cells using the pFB-1xMBP-CtIP-10xHis construct and purified exploiting MBP-tag at the N-terminus and 10xHis-tag at the C-terminus^17^. For the expression of phosphorylated CtIP (pCtIP), *Sf*9 cells were treated with 50 nM Okadaic acid (APExBIO) to preserve the phosphorylated state of the proteins, and 1 µM camptothecin (Sigma) to increase the activation of the protein phosphorylation cascade. Purified recombinant proteins were analyzed by SDS-PAGE denaturing electrophoresis and stained with Coomassie Brilliant Blue (VWR). The final images were acquired with a photo scanner operated with Epson Scan v3.9.4.0 US software and CanoScan 9000F Mark II scanner operated with ImageCapture v6.6(525) software.

### Preparation of oligonucleotide-based DNA substrates

The sequences of all oligonucleotides used for DNA substrate preparation are listed in Supplementary Table 2. The oligonucleotide-based 5ꞌ overhang DNA substrate was prepared with the oligonucleotides X12-4SC and X12-3. The oligonucleotide-based 1 nt gap DNA substrate was prepared with the oligonucleotides X12-4SC, X12-4C_1nt_gap and X12-3. The oligonucleotide-based 1 nt gap DNA substrate with a 5ꞌ biotin was prepared with the oligonucleotides X12-4SC_5ꞌ_B, X12-4C_1nt_gap and X12-3. The oligonucleotide-based 50 bp-long dsDNA substrate was prepared with the oligonucleotides X12-4C and X12-3. The oligonucleotide-based 197 bp-long dsDNA substrate was prepared with the oligonucleotides WHDv2-197mer_bot and WHDv2-196mer_B_top. X12-4SC, X12-4C or WHDv2-197mer_bot oligonucleotides were ^32^P-labeled at the 5ꞌ terminus with [γ-^32^P]ATP (Hartmann Analytic) and T4 polynucleotide kinase (New England Biolabs) according to the manufacturer’s instructions. For experiment in Supplementary Fig. 4d, WHDv2-196mer_B_top was ^32^P-labeled at the 3ꞌ terminus with [α-^32^P]dCTP (Hartmann Analytic) and terminal transferase (New England Biolabs) according to manufacturer’s instructions. The oligonucleotide-based Y-structured DNA substrate was prepared with the oligonucleotides X12-3HJ3 and X12-3TOPL-bis. X12-3HJ3 oligonucleotide was ^32^P-labeled at the 3ꞌ terminus with [α-^32^P]dCTP (Hartmann Analytic) and terminal transferase (New England Biolabs) according to manufacturer’s instructions. The 5ꞌ-0 probe, complementary to a segment 1-21 nt from the DNA break, used for hot annealing assays was ^32^P-labeled at the 5ꞌ terminus with [γ-^32^P]ATP (Hartmann Analytic) and T4 polynucleotide kinase (New England Biolabs) according to the manufacturer’s instructions. Unincorporated nucleotides were removed using Micro Bio-Spin P-30 Tris chromatography columns (Biorad).

### Preparation of plasmid-based DNA substrates

The sequences of all primers used for DNA substrate preparation are listed in Supplementary Table 2. To prepare the 2.3 kbp-long dsDNA substrate, the NBS1_31nt_Nt.BbvCI_nick_20nt_F primer was ^32^P-labeled at the 5ꞌ terminus with [γ-^32^P]ATP (Hartmann Analytic) and T4 polynucleotide kinase (New England Biolabs) according to manufacturer’s instructions. The human *NBS1* gene was then PCR amplified using the labeled NBS1_31nt_Nt.BbvCI_nick_20nt_F primer and the unlabeled NBS1_R primer according to standard procedure. When the nicked 2.3 kbp-long DNA substrate was used, the labeled PCR was digested with Nt.BbvCI (New England Biolabs) and purified using QIAquick PCR purification kit (Qiagen). To prepare the 1.8 kbp-long DNA substrate with nicks at different distances from the 5ꞌ end, the respective forward primers were ^32^P-labeled at the 5ꞌ terminus with [γ-^32^P]ATP (Hartmann Analytic) and T4 polynucleotide kinase (New England Biolabs) according to the manufacturer’s instructions. The labeled primer, together with the 1.8kb_from_nick_PCR_R primer and the HJ30-pFB-MBP-3C-yRmi1 plasmid as template, was then used for PCR-amplification according to standard procedure. The labeled PCR products were then digested with Nt.BspQI (New England Biolabs) and purified using QIAquick PCR purification kit (Qiagen). The nicked 1.5 kbp-long DNA substrate used for hot annealing assays was prepared by PCR amplification of the pG68v2 plasmid using the pG68v2_gapped_HOT_PCR_Fwd and pG68v2_gapped_HOT_PCR_Rev primers. The randomly labeled 2.2 kbp-long substrate was prepared by amplifying the human *NBS1* gene by PCR reaction containing 66 nM [α-^32^P]dCTP (Hartmann Analytic) with the standard dNTPs concentration (200 µM each) and using the NBS1_F and NBS1_R primers. The 2.7 kbp-long substrate was prepared by digesting the pUC19 plasmid with HindIII-HF restriction enzyme (New England Biolabs) according to manufacturer’s instructions and purified by phenol-chloroform extraction and ethanol precipitation. The resulting linear dsDNA was labeled by fill-in at the 3ꞌ end with 0.25 mM of [α-^32^P]dCTP (Hartmann Analytic), dGTP, dATP and 5 U of the Klenow fragment of DNA polymerase I exo- (New England Biolabs). Unincorporated nucleotides were removed using Micro Bio-Spin P-30 Tris chromatography columns (Biorad).

### Exonuclease assays

Exonuclease assays with oligonucleotide-based 5ꞌ overhang or 1 nt gap substrates were performed in 10 µl volume in exonuclease buffer containing 40 mM Tris-HCl pH 8, 4 mM magnesium chloride, 1 mM ATP, 5 mM DTT, 0.1 mg/ml bovine serum albumin (BSA [New England Biolabs]) and 0.5 nM substrate (in molecules). Recombinant proteins were added on ice, and the reactions were incubated at 37°C for 1 h, unless indicated otherwise. Reactions were stopped by adding 0.33 µl of 0.5 M EDTA and 0.66 μl Proteinase K (Roche, 18 mg/ml), and incubated at 50°C for 30 min. An equal amount of formamide dye (95% [v/v] formamide, 20 mM EDTA, bromophenol blue) was added, samples were heated at 95°C for 4 min and separated on 15% denaturing polyacrylamide gels (ratio acrylamide:bisacrylamide 19:1 [Biorad]). After fixing in a solution containing 40% methanol, 10% acetic acid and 5% glycerol for 30 min, the gels were dried on 3MM chromatography paper (Whatman), exposed to storage phosphor screens (GE Healthcare) and scanned with Typhoon FLA 9500 Phosphor Imager (GE Healthcare). Exonuclease assays with plasmid-based substrates were performed in 15 µl volume in exonuclease buffer containing 25 mM Tris-HCl pH 7.5, 5 mM magnesium chloride, 1 mM manganese chloride, 1 mM ATP, 1 mM DTT, 0.25 mg/ml BSA and 0.5 nM substrate (in molecules). Recombinant KU was added on ice, and the reactions were pre-incubated at 37°C for 10 min. The rest of the proteins were then included in the reaction, and the samples were incubated at 37°C for 1 h. Reactions were stopped by adding 0.5 µl of 0.5 M EDTA and 1 μl Proteinase K, and incubated at 50°C for 30 min. An equal amount of formamide dye (95% [v/v] formamide, 20 mM EDTA, bromophenol blue) was added, samples were heated at 95°C for 4 min and analyzed as indicated above for oligonucleotide-based exonuclease assays. Signals were quantified using ImageJ2 (NIH) and plotted with Prism 10 (GraphPad).

### Hot annealing assays

Hot annealing assays with plasmid-based nicked substrates were performed as indicated above for the corresponding exonuclease assays. Differently, the reactions were stopped by adding 1 µl Proteinase K and 5 µl of 2% HA stop solution (100 mM Tris-HCl pH 7.5, 30 mM EDTA, 0.2% sodium dodecyl sulfate [SDS], 30% glycerol, bromophenol blue) and incubating at 37°C for 1 h. The reactions were then supplemented with magnesium chloride to a final concentration of 10.5 mM and with the respective labeled oligonucleotide probe to a final concentration of 6.1 nM. The samples were incubated at 55°C for 3 min and allowed to cool down overnight. The following day the reaction products were separated on 1% agarose gel in TAE buffer. The gels were dried on DE81 chromatography paper (Whatman) and analyzed as described above. Signals were quantified using ImageJ2 (NIH) and plotted with Prism 10 (GraphPad).

### Electrophoretic mobility shift assays

Electrophoretic mobility shift assays were performed in the same reaction buffer and incubated for the same time as described above for the corresponding exonuclease assays. Upon incubation at 37°C with the respective recombinant proteins, reactions were supplemented with 5 µl of EMSA loading dye (50% glycerol, bromophenol blue).

Samples with oligonucleotide-based DNA substrate were separated on 4% polyacrylamide gels (ratio acrylamide:bisacrylamide 19:1 [Biorad]), dried on 17CHR chromatography paper (Whatman), exposed to storage phosphor screens (GE Healthcare) and scanned with Typhoon FLA 9500 Phosphor Imager (GE Healthcare). Samples with plasmid-based DNA substrate were instead analyzed by 1% agarose gel electrophoresis, dried on DE81 chromatography paper (Whatman) and imaged as described above. Signals were quantified using ImageJ2 (NIH) and plotted with Prism 10 (GraphPad).

### Helicase assays

Helicase assays with oligonucleotide-based Y-structured DNA substrate were performed in 15 µl volume in reaction buffer (25 mM Tris-acetate pH 7.5, 5 mM magnesium acetate, 1 mM ATP, 1 mM DTT, 0.1 mg/ml BSA, 1 mM phosphoenolpyruvate [PEP], 80 U/ml pyruvate kinase [Sigma] and 50 mM NaCl) with 0.1 nM DNA substrate (in molecules). Recombinant proteins were added as indicated. Reactions were incubated at 37°C for 30 min and stopped by adding 5 µl of 2% stop solution (150 mM EDTA, 2% SDS, 30% glycerol, bromophenol blue) and 1 µl of Proteinase K and incubated at 37°C for 10 min. To avoid re-annealing of the substrate, the 2% stop solution was supplemented with a 20-fold excess of the unlabeled oligonucleotide with the same sequence as the ^32^P-labeled one. The products were separated by 10% polyacrylamide gel electrophoresis, dried on 17 CHR chromatography paper (Whatman) and analyzed as described above. Helicase assays with pUC19-based dsDNA substrate were performed in 15 µl volume in 25 mM Tris-acetate pH 7.5, 2 mM magnesium acetate, 1 mM ATP, 1 mM DTT, 0.1 mg/ml BSA, 1 mM PEP, 80 U/ml pyruvate kinase, 46 mM NaCl and 0.2 nM substrate (in molecules). Recombinant proteins were then added on ice and the reactions were incubated at 37°C for 30 min. Reactions were stopped by adding 5 µl of 2% stop solution (150 mM EDTA, 2% SDS, 30% glycerol, bromophenol blue) and 1 µl of Proteinase K and incubated at 37°C for 15 min. Samples were analyzed by 1% agarose gel electrophoresis. Gels were dried on DE81 chromatography paper (Whatman) and analyzed as described above. Signals were quantified using ImageJ2 (NIH) and plotted with Prism 10 (GraphPad).

### DNA end resection assays

DNA end resection assays with randomly labeled PCR-based dsDNA substrate were performed in 15 µl volume in 25 mM Tris-acetate pH 7.5, 2 mM magnesium acetate, 1 mM ATP, 1 mM DTT, 0.1 mg/ml BSA, 1 mM PEP, 80 U/ml pyruvate kinase and 1 nM substrate (in molecules). NaCl was added to the reaction buffer to a final concentration of 50 mM considering the salt coming from protein storage or dilution buffers. Human RPA was included to saturate all ssDNA, as indicated. Additional recombinant proteins were then added on ice, and the reactions were incubated at 37°C for 30 min. Reactions were stopped by adding 5 µl of 2% stop solution (150 mM EDTA, 2% SDS, 30% glycerol, bromophenol blue) and 1 µl of Proteinase K and incubated at 37°C for 15 min. Samples were analyzed by 1% agarose gel electrophoresis. Gels were dried on DE81 chromatography paper (Whatman) and analyzed as described above. DNA end resection assay with the MRN complex and phosphorylated CtIP were performed in 15 µl volume in nuclease buffer containing 25 mM Tris-HCl pH 7.5, 5 mM magnesium chloride, 1 mM manganese chloride, 1 mM ATP, 1 mM DTT, 0.25 mg/ml BSA and 0.5 nM substrate (in molecules). Recombinant KU and DNA-PKcs were added on ice, and the reactions were pre-incubated at 37°C for 10 min. The rest of the proteins were then included in the reaction, and the samples were incubated at 37°C for 1 h 30 min. Reactions were stopped by adding 0.5 µl of 0.5 M EDTA and 1 μl Proteinase K, and incubated at 50°C for 30 min. An equal amount of formamide dye (95% [v/v] formamide, 20 mM EDTA, bromophenol blue) was added, samples were heated at 95°C for 4 min and separated on 15% denaturing polyacrylamide gels (ratio acrylamide:bisacrylamide 19:1 [Biorad]). After fixing in a solution containing 40% methanol, 10% acetic acid and 5% glycerol for 30 min, the gels were dried on 3MM chromatography paper (Whatman), exposed to storage phosphor screens (GE Healthcare) and scanned with Typhoon FLA 9500 Phosphor Imager (GE Healthcare). Signals were quantified using ImageJ2 (NIH) and plotted with Prism 10 (GraphPad).

### KU or DNA-PK displacement assays

For KU or DNA-PK displacement assays, resection of either unlabeled 1 nt gap DNA substrate or unlabeled blunt-ended 197 bp-long DNA substrate was carried out in the same buffer as above, except that the substrate concentration was 5 nM (in molecules). The reactions were incubated as above. After the incubation with the indicated recombinant proteins, the reaction was supplemented with 0.5 nM of 5’ ^32^P-labeled 50 bp-long dsDNA, incubated at 37°C for 5 min and then mixed with 5 µl of EMSA loading dye (50% glycerol, bromophenol blue). The samples were separated on a 4% polyacrylamide gel in TAE buffer. The gels were dried on 17CHR chromatography paper (Whatman) and analyzed as above. Signals were quantified using ImageJ2 (NIH) and plotted with Prism 10 (GraphPad).

### ybbR-KU complex labeling

ybbR-KU (KU70/10xHis-ybbR-KU80) was purified as described earlier. Coenzyme A conjugation to Sulfo Cy3 maleimide and purification of Sfp synthase were performed as described previously^45^. Labeling was carried out overnight at 4°C in a reaction containing 2 μM ybbR-KU, 10 μM Sfp synthase, 10 μM CoA-Cy3 in Sfp labeling buffer (25 mM Tris-HCl pH 8.0, 1 mM DTT and 10 mM magnesium chloride). Excess dye was removed by preliminary desalting using a HiTrap desalting column (Cytiva), followed by two rounds of buffer exchange with Zeba columns (Thermo Fisher Scientific) into storage buffer (20 mM 25 mM Tris-HCl pH 8.0, 150 mM NaCl, 1 mM DTT, 10% glycerol). The labeled protein was flash frozen and stored at −80°C for long-term usage. Labeling efficiency was found to be ∼90 % as assessed by measuring absorbance using nanodrop (Thermo Fisher Scientific).

### Single-molecule imaging by TIRF microscopy

DNA substrate used in the single-molecule studies was assembled in an annealing reaction by heating the oligos oPS342_Biot, oPS342 and oPS407 to 80°C and cooling them slowly to 4°C (−1°C/min). The sequences of all oligonucleotides used for DNA substrate preparation are listed in Supplementary Table 2. Coverslips and slides were cleaned, passivated and assembled into flow cells as described earlier^46^. The flow cell was further passivated with BSA (2 mg/ml) for 15 min prior to start of the experiment. DNA substrate was tethered to the coverslip using biotin-streptavidin linkage and 2 nM of fluorescently labeled ybbR-KU was flowed into the microchannel for 30 sec to allow most of the DNA molecules to be bound by KU. Excess KU was washed from the flow cell with WRN interaction buffer (40 mM Tris-HCl pH 8, 4 mM magnesium chloride, 5 mM DTT, 1mM ATP and 0.1 mg/ml BSA). 5 nM WRN supplemented with oxygen scavenging system (5 mM protocatechuic acid [PCA; Sigma]; 0.1 mM protocatechuate 3,4-dioxygenase [PCD; Sigma] and 1 mM Trolox) in the WRN interaction buffer was flowed into the microchannel. Imaging was carried out on a custom built TIRF microscope by alternating excitation with the 532 nm and 640 nm lasers and recorded on an EMCCD camera (Hamamatsu).

### Analysis of single-molecule imaging data

All single-molecule analysis and plotting were performed using custom written python scripts using standard libraries^46^. Survival probability curves were generated using the `lifelines` python package. Step-detection was used to obtain the lifetimes of KU or 5′ DNA from intensity traces. Data obtained from all experiments were right censored and a binary ‘censorship’ vector was passed as input for obtaining the final survival probability curve. Confidence interval (shaded area) for the estimated survival was computed at each data point using the Greenwood formula.

### DNA substrate for C-Trap

C-Trap experiments were performed using dsDNA molecules of 22,142 bp containing four 60 bp-long branches, each one carrying an internal 1 nt gap and labelled with ATTO647N at the 5’ terminus of each branch. The central part of the construct was obtained by digestion of the large C-Trap plasmid *4x poly-BbvCI*^31^, which contains four poly-BbvCI regions. Briefly, the plasmid was digested with BssHII (New England Biolabs) to linearize the DNA and simultaneously treated with the nicking enzyme Nt.BbvCI (New England Biolabs), introducing five nicks on the same DNA strand within each poly BbvCI region. During subsequent heat inactivation of the enzymes, the short 15-16 nt fragments generated by nicking were released, resulting in four 63 nt single-stranded gaps, separated by 3,693 bp, 4,211 bp, and 3,986 bp, and positioned 5,571 bp and 4,425 bp from the DNA termini, respectively. The resulting linear dsDNA containing four ssDNA gaps was used directly, without further purification, as the backbone molecule for the assembly of the short branches. Short branches were assembled following de Bragança *et al.* by annealing three partially complementary oligonucleotides to form a 60 bp-duplex stem with an internal 1 nt gap, with a blunt end on one side and two non-complementary single-stranded extensions on the opposite side^47^. These 31 and 32 nt-long extensions were designed to be complementary to the 63 nt ssDNA gaps generated at the poly-BbvCI regions. Oligonucleotides for the short branches (see Supplementary Table 2 for the sequences) were annealed by heating to 95°C for 5 min and cooling to 20°C at −1°C min⁻¹ in 10 mM Tris-HCl (pH 8.0), 1 mM EDTA, 200 mM NaCl, and 5 mM magnesium chloride. The assembled branch structures were then hybridized to the backbone DNA at a 200-fold molar excess. The mixture was heated to 80°C for 5 min and cooled to 30°C at −0.5°C min⁻¹, with the dwell time increased by 10 sec per min, in 50 mM Tris-HCl (pH 8.0), 1 mM EDTA, and 100 mM NaCl, as described previously^48^. Finally, without further purification, the construct was ligated to a 20-fold molar excess of highly biotinylated ∼1 kb DNA handles ending in MluI, using T4 DNA Ligase (New England Biolabs) for 15 h at 16°C to seal all remaining nicks. Handles for C-Trap constructs were prepared by PCR (see Supplementary Table 2)^31^. The resulting short-branched OT-Curtains substrates were ready for use without further purification.

### C-Trap experiments

Optical tweezers and fluorescence measurements were performed using a commercial integrated platform combining dual optical traps with three-color confocal fluorescence microscopy (C-Trap, Lumicks). Experiments were carried out in a five-channel microfluidic flow cell in which channels are separated by laminar flow. Channels 1-3 were used for bead trapping, DNA tether formation, and DNA integrity verification, respectively, while channels 4 and 5 were dedicated to protein loading and activity visualization. Briefly, 4.34 μm streptavidin-coated polystyrene beads (SVP-40-5, Spherotech) were optically trapped in PBS buffer (channel 1). A single DNA molecule was then tethered between the two trapped beads in channel 2, which contained 6-10 pM of the four-branch DNA construct diluted in PBS. Channel 3 contained activity buffer (40 mM Tris-HCl pH8, 4 mM MgCl_2_, 5 mM DTT, 0.1 mg/ml BSA) and was used to verify the integrity of the DNA construct and to perform control measurements of the fluorescence lifetime of the ATTO647N-5’ end labelled branches. Kymographs were generated by line scanning along the DNA molecule at 35-40 ms per line. For the KU binding assay, the DNA tether was briefly transferred to channel 4 containing 15-50 nM JF549i-KU in activity buffer. Fluorescent KU was produced by labelling the KU heterodimer with a Halo tag with Janelia Fluor Dye JF549i-HaloTag ligand^31^. To assess WRN activity in the absence of KU, channel 4 contained 20 nM WRN in the same buffer supplemented with 1 mM ATP. To study WRN activity on KU-bound DNA ends, the DNA construct was sequentially moved to channel 4 (containing KU) and subsequently to channel 5 (containing 20-30 nM WRN), where WRN activity was monitored. Trap stiffness was set to ∼0.3 pN·nm^-1^. JF549i and ATTO647N fluorescence were excited using 532 nm and 639 nm lasers, respectively, and emission was collected using 545-620 nm (green) and 650-750 nm (red) bandpass filters. Laser power was set at 5% for green and 1.5% for red excitation, which corresponded to a power of 0.25 μW and 0.18 μM at the objective. All experiments were performed at room temperature.

### Analysis of C-Trap data

Data generated by the C-Trap as HDF5 format were processed to extract photon count profiles from each fluorescent DNA branch. Custom-written Python scripts were used to export kymograph data as ASCII matrix files, which were subsequently imported into a custom-written LabVIEW program for analysis. To obtain the intensity profile over time for each gap, a 14-pixel-wide region of interest (ROI; 700 nm, given a pixel size of 0.05 µm per pixel) encompassing the branch was selected. Photon counts were summed along the DNA Y-axis at each time point, with the temporal resolution determined by the C-Trap acquisition settings (typically 30-50 ms per line scan). An additional ROI located in a branch-free region of the DNA was selected for each kymograph to estimate the background signal. Raw intensity traces were background-subtracted. Then, background-corrected signals were smoothed using a Savitzky-Golay filter (a 50-point window, second-order polynomial). The lifetime of the fluorescent signals per branch under different experimental condition was quantified for statistical analysis. Both boxplots and smoothed intensity profiles were generated using with OriginPro software.

### Protein interaction assays

To test the interaction between BRCA1-BARD1 and WRN variants, 1 µg of anti-BRCA1 antibody (Santa Cruz Biotechnology, sc-6954) was captured on 10 µl Protein G magnetic beads (Dynabeads, Invitrogen) by incubating at 4°C for 1 h with gentle rotation in 50 µl PBS-T (PBS with 0.1% Tween-20 [Sigma]). The beads were washed 2 times on a magnetic rack with 150 µl PBS-T and then mixed with 1 µg of BRCA1-BARD1 (bait) in 60 µl immunoprecipitation buffer (25 mM Tris-HCl pH 7.5, 1 mM DTT, 3 mM EDTA, 0.20 µg/µl BSA, 100 mM NaCl) and incubated at 4°C for 1 h with gentle rotation. Beads were washed 3 times with 150 µl wash buffer (25 mM Tris-HCl pH 7.5, 1 mM DTT, 3 mM EDTA, 80 mM NaCl, 0.05% Triton-X [Sigma]). 1 µg of WRN WT or 4 µg of WRN L0 or L1 (pray) were then added to the beads in 60 µl immunoprecipitation buffer (25 mM Tris-HCl pH 7.5, 1 mM DTT, 3 mM EDTA, 0.20 µg/µl BSA, 100 mM NaCl) and incubated at 4°C for 1 h with gentle rotation. Beads were again washed 3 times with 150 µl wash buffer (25 mM Tris-HCl pH 7.5, 1 mM DTT, 3 mM EDTA, 80 mM NaCl, 0.05% Triton-X) and proteins were eluted by boiling the beads in SDS buffer (50 mM Tris-HCl pH 6.8, 1.6 % SDS, 100 mM DTT, 10% glycerol, 0.01% bromophenol blue) at 95°C for 3 min. Avidin (Sigma) was added to the eluate as a stabilizer. The eluate was separated on a mPAGE 4-12% Bis-Tris precast gel (Millipore) and proteins were detected by western blotting using anti-His antibody (Invitrogen PA1-983B, 1:1,000). The final images were acquired with Fusion FX7 capture software (Vilber Imaging).

### Mass photometry

Mass photometry measurements were performed on a TwoMP mass photometer (Refeyn Ltd). First, borosilicate microscope glass plate (No. 1.5 H thickness, 24 x 50 mm, VWR) were cleaned by sequential soaking in Milli-Q-water, isopropanol and Milli-Q-water followed by drying under a stream of clean nitrogen. Next, silicone gaskets (CultureWell Reusable Gasket, Grace Bio-Labs) were placed on the clean coverslip to create a defined well for sample delivery. To convert optical reflection-interference contrast into a molecular mass, a known protein size marker (NativeMark Unstained Protein Standard, Invitrogen) was measured on the same day. For mass measurements, gaskets were filled with 18 µl measurement buffer (25 mM Tris-HCl pH 7.5, 150 mM NaCl) to allow focusing the microscope onto the coverslip surface. Subsequently, 25 nM of DNA-PKcs was added into the well (final volume, 20 µl) and sample binding to the coverslip surface was monitored for 1 min using the software AcquireMP (Refeyn Ltd). Data analysis was performed using DiscoverMP software (Refeyn Ltd).

### Evolutionary conservation analysis of the KBM motif in WRN-like proteins

Multiple sequence alignment (MSA) of the N-terminal KBM (KU-Binding Motif) from representative eukaryotic species was generated using the MAFFT program and represented using Jalview^49^.

### Cell lines and cell culture

The osteosarcoma cell line (U2OS) was obtained from the American Type Culture Collection (ATCC). U2OS CTRL, DNA-PKcs KO and WRN KO have been obtained and maintained in culture^27,50^. The HCT116-WRN-Bd-TAG cell line was kindly provided by Prof. J. Rouse (University of Dundee, UK)^51^. All cell lines were authenticated by the corresponding vendors or establishers. In addition, metaphase chromosome analysis was performed to confirm that these cell lines had the expected ploidy and chromosome number. All cells were cultured in Dulbecco’s modified Eagle’s medium (DMEM/Glutamax, Thermo Fisher Scientific) supplemented with 10% FBS (Thermo Fisher Scientific) and 1% pen/strep (Thermo Fisher Scientific), at 37°C in a humidified incubator with 5% CO2. Cells were regularly tested for mycoplasma (MycoAlert, Lonza) and shown to be negative.

### Cell treatment for mitotic DNA synthesis (MiDAS) analysis

To induce replication stress, cells were treated with 0.3 μM Aphidicolin (APH), for the duration specified in the flowchart of the relevant figures. To degrade WRN in late G2 and early mitosis in parallel with a control in the HCT116-WRN-Bd-TAG cell line, the cells were treated with BromoTag® AGB1 (Biotechne, cat. 7686; 500 nM), BromoTag® cis-AGB1 (Biotechne, cat. 7687; 500 nM) as shown in the flowchart in Fig. 5h. In addition, STL127705 (MedChem Express, cat. HY-122727; 100 μM) was used to inhibit KU heterodimer function, and Nedisertib (MedChem Express, cat. HY-101570; 1 μM) was used to inhibit DNA-PK function. For MiDAS analysis, to enrich mitotic cells, asynchronous cells were arrested in the G2 phase using CDK1 specific inhibitor RO3306 (APExBIO; 7 µM) as shown in the flowchart of each experiment. Cells were then washed with pre-warmed (37°C) PBS (Thermo Fisher Scientific) three times within 5 min and subsequently released into pre-warmed (37°C) culture medium containing EdU (Thermo Fisher Scientific; 40 µM) for 30 min. Mitotic cells were harvested by ‘mitotic shake-off’ and fixed with 4% PFA fixation buffer (4% PFA, 250 mM HEPES, 1x PBS, 0.4% Triton X-100) for 15 min in room-temperature (RT) before immunofluorescence (IF) analysis.

### Cell treatment for DNA damage signaling and KU foci analysis

U2OS CTRL, DNA-PKcs KO and WRN KO cells were treated 24 h after seeding for 2 h with 0.2% DMSO or 10 nM Prexasertib (CHK1i, LY2606368, Selleckchem, cat. S717804) or 10 µM KU-55933 (ATMi, Selleckchem, cat. S1092). During the last hour of incubation, camptothecin (CPT, Sigma, cat. C9911) was added at 1 µM. When indicated cells were exposed to X-Ray irradiation using a calibrated irradiation system Faxitron RX-650 (130 kV, 5 mA).

### KU foci immunodetection and quantification

U2OS CTRL, DNA-PKcs KO and WRN KO cells were seeded at 55,000 cells/well in 4-well plate on #1.5 thickness glass coverslips (VWR, cat. R631-0150). At the end of the treatment, cells were washed 3 times in PBS and incubated 3 min at RT in CSK buffer (10 mM PIPES pH 7.0, 100 mM NaCl, 300 mM sucrose, 3 mM magnesium chloride) containing 0.7 % Triton X-100 and 0.3 mg/ml Ribonuclease A (CSK-R)^52^. After three washes in PBS, cells were again incubated 3 min in CSK+R, washed three times, fixed with 2% paraformaldehyde for 20 min and washed again. Incubation in blocking buffer (5% BSA [Sigma, cat. A7030], 5% goat serum [Sigma, cat. G6767] in PBS-T [PBS 0.1% Tween-20]) was carried out 1 h at RT, before 80 min incubation at RT with primary anti-PCNA (Abcam ab18197, 1:2,000) and anti-KU80 (Thermo Fisher Scientific, MA2933, clone 111, 1:500) diluted in blocking buffer. Washes in PBS-T were performed before and after the incubation for 45 min with highly cross absorbed secondary antibodies (1:1,500 in blocking buffer) anti-mouse (Invitrogen A32766) and anti-rabbit (Invitrogen A32754) coupled to AlexaFluor 488 and 594, respectively. Cells were finally stained with DAPI (2 µg/ml) or DRAQ5 (1:1,200) in PBS for 15 min at RT. Coverslips were mounted with Vectashield (Vector laboratories). Z-stacks were acquired in Leap mode (273 µm interval, 3.8 µm average thickness) on a Zeiss Elyra 7 Lattice 3D-SIM super resolution microscope fitted with a 63X objective (PLANAPO NA 1.4, Zeiss) and dual sCMOS cameras (pco.edge). 3D-SIM reconstructions were performed with Zen Blue 3.3 (Zeiss). Between 30 and 50 nuclei were analyzed per condition and per experiment. KU foci quantification was performed using Fiji64b/ImageJ. Briefly, nuclei were segmented using the DAPI or DRAQ5 channel and the 3D Object counter function (min. size=50) was used to count the number of foci in the nucleus of PCNA positive cells (nuclear staining with typical pattern). The threshold used for KU foci detection was established in each experiment and corresponds to the average of the automatic threshold given by the 3D Object counter function on a positive control (U2OS irradiated with 7.2 or 10 Gy of X-rays and post-incubated 5 min). The graph was generated using Prism (v.10, GraphPad) after subtracting the average number of KU focus measured in the untreated condition to the numbers of KU focus measured in each condition in the same cell background. Representative images correspond to z-projections performed in Zen Blue 3.3 (Zeiss) and assembled using Adobe Illustrator.

### Plasmids and transfection

Once the cells reached 70% confluency, the culture medium was replaced with OptiMEM Reduced Serum Medium (Thermo Fisher Scientific, cat. 31985070). A transfection mixture was prepared by combining plasmid DNA (plasmids expressing wild type or mutant WRN: pcDNA3.1-WRN_WT-2xFlag, pcDNA3.1-WRN_E84A_K577M-2xFlag, pcDNA3.1-WRN_W18G-2xFlag, pcDNA3.1-WRN_W1410G-2xFlag, pcDNA3.1-WRN_W18G_W1410G-2xFlag; 2 μg per well of a 6-well plate) with FuGENE HD Transfection Reagent (6 μl per well; Promega, cat. E2312) and DMEM following manufacturer’s instructions. The mixture was incubated at RT for 15 min, then added dropwise to the cells.

RNAi was performed using Lipofectamine RNAiMax reagent (Thermo Fisher Scientific) according to the manufacturer’s instructions. Gene specific siRNAs used in experiments: KU70 si1: 5’-GCUCCACAGGUUGAAACUUdTdT; si2: 5’-GCUUCCAGCUCGUCUUCUUdTdT, KU80 si1: 5’-GCAUAGACACCUGAAGCUAdTdT, si2: 5’-GGUUCUCAACAAGCUGACUdTdT. In each case, 80 nM siRNAs were used to target expression of a specific protein.

### MiDAS foci detection

MiDAS foci detection was carried out following an established protocol^53^. In brief, fixed mitotic cells were first blocked with blocking buffer (3% BSA in 1x PBS containing 0.5% Triton X-100) overnight at 4°C. EdU detection was then performed using Click-IT chemistry following the manufacturer’s instructions (Click-IT EdU; Alexa fluor 594, Imaging Kits, Life Technologies). Images with EdU foci were captured using an Olympus BX63 microscope and analyzed with CellSens (Olympus), and foci were counted manually with samples identity unknown to the counter.

### Western blot analysis

Western blots for MiDAS experiments shown in Fig. 5b,i and Supplementary Fig. 6d were carried out as follow. Cells were harvested by trypsinization and centrifugation at 300 g for 5 min. Cell pellets were lysed with cell extraction buffer (Thermo Fisher Scientific) supplemented with 1 mM PMSF (Sigma), PhosSTOP (Merck) and Complete protease inhibitor cocktail (Merck) on ice for 30 min. The lysates were then sonicated using a Soniprep 150 Plus sonicator (MSE). A Pierce BCA Protein Assay Kit (Thermo Fisher Scientific) was used to quantify the protein concentration following the manufacturer’s protocol. Then, 20 µg of protein per sample were mixed with NUPAGE SDS sample buffer (Thermo Fisher Scientific) and incubated at 90°C for 5 min before being separated on a BOLT 4–12% bis-tris gel (Thermo Fisher Scientific) and transferred to a PVDF membrane (Amersham Pharmacia). The membrane was blocked with 5% skimmed-milk powder (Sigma) in PBST buffer for 1 h at RT before further incubation at 4°C with primary antibody (diluted in 5% milk) overnight. The membrane was then washed three times with PBS-T (with 20 min incubation between each time), incubated with a secondary antibody diluted in 5% milk for 1 h at RT and then washed an additional three times in PBS-T (with 20 min incubation between each time). The membrane was then imaged using Luminata Forte HRP substrate (Merck Millipore) and an Imager 600 system (Amersham). For Supplementary Fig. 6f, U2OS CTRL, DNA-PKcs KO and WRN KO whole cell extracts, protein dosage and western blotting were carried out as described previously^50^, with the following modifications: equivalent protein amounts were denaturated at 95°C for 5 min, separated on SDS-PAGE gels (Invitrogen NuPAGE 4-12 % Bis-Tris pre-cast gels) before transfer for 1 h in Tris-Glycine 20% ethanol transfer buffer onto PVDF Hybond membranes (Amersham). Total protein staining with AdvanStain Iris (Advansta) controlled homogeneous loading and prestained protein ladder (EZ-Run) allowed cutting the membrane into stripes to simultaneously blot multiple antibodies. Western blotting was performed as previously described^50^, and images were acquired with Odyssey XF imager (LICORbio). Antibodies used in this study are: anti-pS296-CHK1 (Cell Signaling Tech. 2349; 1:1,000), anti-pS345-CHK1 (Cell Signaling Tech. 2341, 1:1,000), anti-CHK1 (Santa Cruz Biotech. sc-8408, 1:1,000), anti-DNA-PKcs (Thermo Fisher Scientific MA5-13238, clone 18-2, 1:5,000), anti-Flag (Sigma-Aldrich F7425, 1:3,000), anti-pS824-KAP1 (Bethyl lab. IHC-00073, 1:1,000), anti-KU70 (Abcam ab83501, 1:1,000), anti-KU80 (Abcam ab119935, 1:1,000), anti-pS4/S8-RPA32 (Bethyl lab. A300-245A, 1:1,000), anti-pS33-RPA32 (Cell Signaling Tech. 10148, 1:1,000), anti-RPA32 (Abcam ab2175, 1:1,000), anti-Vinculin (Santa Cruz Biotech. sc-73614, 1:1,000), anti-α-Tubulin (Sigma-Aldrich T9026, 1:2,000), anti-WRN (Abcam ab241545, 1:500 or Sigma-Aldrich W0393, 1:1,000), peroxidase anti-mouse (Sigma-Aldrich A4416, 1:5,000), peroxidase anti-rabbit (Sigma-Aldrich A6667, 1:5,000), HRP-coupled anti-rabbit (for Supplementary Fig. 5f, Jackson Immunoresearch 111-035-003, 1:10,000) and HRP-coupled anti-mouse (for Supplementary Fig. 5f, Jackson Immunoresearch 115-035-003, 1:10,000).

### Statistics and reproducibility

Sample size or number of technical (for biochemical assays) and biological (for cellular assays) replicates were chosen based on what is common in the field, and what was practical to do. A minimum of three independent replicates was performed for each biochemical experiment to support statistical analysis, when required. Where indicated, a representative experiment from independent repeats with similar results was displayed. Protein-interaction assays were performed two times. Statistical analysis of all biochemical assays was performed with ordinary one-way ANOVA followed by Sidak multiple t-test, while MiDAS foci detection experiments were analyzed by two-tailed non-parametric Mann–Whitney test.

## Acknowledgments

We thank members of the Cejka laboratory for their critical comments on this manuscript. The Swiss National Science Foundation (SNSF) (Grants 310030_207588 and 320030-236167) and the European Research Council (ERC) (Grant 101018257) support the research in the Cejka laboratory. This work is supported by the Danish National Research Foundation (DNRF115), European Union (H2020/Marie Skłodowska-Curie Actions; Antihelix 859853), and Danish Independent Research Fund (4285-00108B) to Y.L. Agencia Estatal de Investigación (AEI/10.13039/501100011033), Ministerio de Ciencia, Innovación y Universidades and co-funded by the European Regional Development Fund (ERDF-EU) funded the work at the Moreno-Herrero laboratory (PID2023-146110NB-I00) and the work of Rivera-Calzada (PID2023-146110NB-I00). Moreno-Herrero and Rivera-Calzada were also supported by the Autonomous Region of Madrid through the “Dirección General de Investigación e Innovación Tecnológica” through the R&D activities program with reference TEC-2024/TEC-158 and acronym TecNanoBio-CM. Britton laboratory received support from Fondation ARC program 2024 (ARCPGA2023120007404_7962) and from IT Cancer of Inserm within the framework of the 2021-2030 Cancer Control Strategy, on funds administered by Inserm (PCSI 2024 MSI&WRN, 24CP071-00). M-J. P., S.B. and P. Calsou acknowledge the imaging facility TRI, member of the national infrastructure France-BioImaging infrastructure supported by the French National Research Agency (ANR-24-INBS-0005 FBI BIOGEN). P. Calsou is a scientist from INSERM. Work in the Charbonnier laboratory is supported by the French National Research Agency (ANR-20-CE11-0026). V.R. and J-B.C. acknowledge access to the I2BC Prot-Ex platform and to the French Infrastructure for Integrated Structural Biology (FRISBI; ANR-10-INBS-0005). This work was supported by Harvard Medical School Dean’s innovation grant and National Institutes of Health grant-R01CA272436 to J.J.L. Work in the Modesti laboratory is supported by Agence Nationale de la Recherche (ANR-23-CE11-0039-01). R.G. was granted access to the HPC resources of IDRIS under the allocation 2025-AD010314343R2 made by GENCI. R. C. acknowledges support from the Spanish Ministry of Universities through a predoctoral contract PREP2023-001116 funded by MCIN/AEI/10.13039/501100011033 and by FSE+, held at the Spanish National Research Council (CSIC). We thank the group of Oscar Llorca (Centro Nacional de Investigaciones Oncológicas, Madrid) for the support in the preparation of labelled Ku protein. We thank Katheryn Meek (Michigan State University) for preparing the DNA-PK expression construct. We thank Ian D Hickson (University of Copenhagen) for helpful discussions.

## Author contributions

I.C., and P. Cejka designed the study. I.C. prepared most of the recombinant proteins, carried out and analyzed all the biochemical experiments. S.A.B performed the MiDAS experiments with the supervision of Y.L. R.C. and S.H. carried out the C-Trap experiments with the supervision of F.M.-H. C.A.-R. constructed DNA substrates for C-Trap experiments. A.R.-C. labeled human KU for C-Trap experiments. M-J.P. performed the KU foci assays with the supervision of S.B. P.S. performed the FRET-based assays with the supervision of J.J.L. J.K. and S.Z. purified human KU and WRN L0 and L1 variants with the supervision of J-B.C. and V.R. A.J. performed the helicase assay with Werner syndrome mutants. R.T. purified DNA-PKcs. M.M. provided the plasmid and expertise for DNA-PKcs preparation. V.R., S.B. and P. Calsou contributed to initial design of the research. R.G. performed the evolutionary conservation analysis. I.C. and P. Cejka wrote the manuscript with contributions from all authors.

## Data and code availability

All relevant data generated or analyzed during this study are included in this published article and its supplementary information file. Movies underlying mass photometry analysis and single-molecule source data will be uploaded to a public repository upon acceptance. Source data are provided with this paper including uncropped images of gels and blots. Custom-written scripts used for the analysis of single-molecule FRET data were described previously^46^. Custom-written scripts used for the analysis of single-molecule C-Trap data were described^31^ and deposited in https://github.com/Moreno-HerreroLab/C-TrapDataProcessing.

## Additional Information

Supplementary Information is available for this paper. Correspondence and requests for materials should be addressed to Petr Cejka.

## Supplementary Information

**Supplementary Figure 1.**
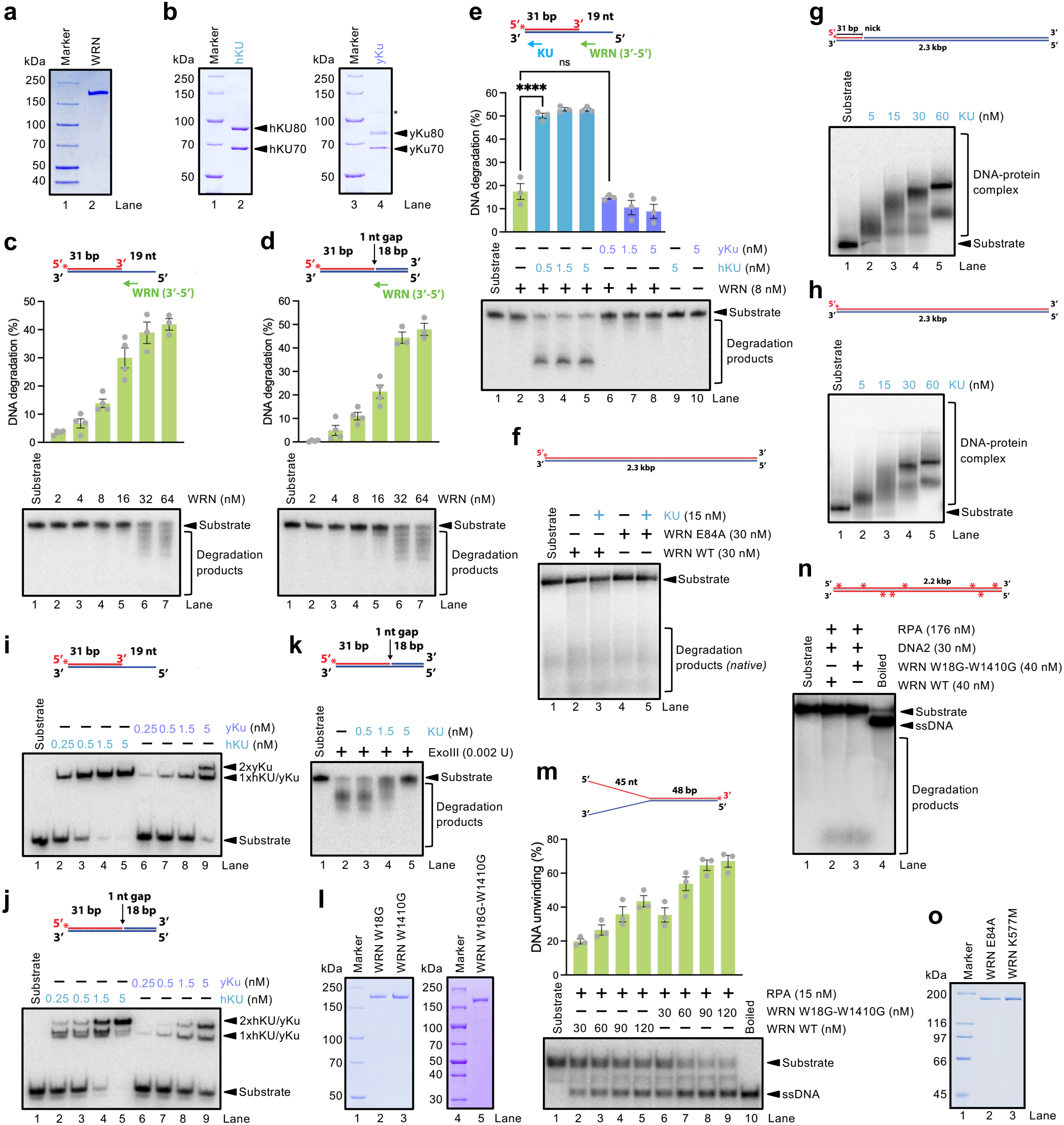
KU promotes WRN exonuclease activity at DNA double-strand breaks. **a**, Recombinant WRN used in this study. The polyacrylamide gel was stained with Coomassie Brilliant Blue. **b**, Recombinant human KU (hKU) complex (left) and yeast Ku (yKu) complex (right) used in this study. The polyacrylamide gels were stained with Coomassie Brilliant Blue. Black asterisk (*) indicates an unspecific band. **c**, Exonuclease assays with WRN on a 5ꞌ overhang DNA substrate. Top, a schematic of the substrate. Red asterisk (*) represents the position of the radioactive label. Middle, quantitation of DNA degradation. Averages shown; error bars, SEM; n=4 (for the first four concentrations) and n=3 (for the last two concentrations). Bottom, a representative assay. **d**, Exonuclease assays with WRN on a 1 nt gap DNA substrate. Top, a schematic of the substrate. Red asterisk (*) represents the position of the radioactive label. Middle, quantitation of DNA degradation. Averages shown; error bars, SEM; n=4 (for the first four concentrations) and n=3 (for the last two concentrations). Bottom, a representative assay. **e**, Exonuclease assays with WRN, in the absence or presence of human KU (blue) or yeast Ku (green), on a 5ꞌ overhang DNA substrate. Top, a schematic of the substrate. Red asterisk (*) represents the position of the radioactive label. Middle, quantitation of DNA degradation. Averages shown; error bars, SEM; n=3. (ns) *P*=0.59 (not significant), (****) *P*<0.0001, ordinary one-way ANOVA followed by Sidak multiple t-test. Bottom, a representative assay. **f**, Exonuclease assays with WRN wild type (WT) or exonuclease-dead (E84A), in the absence or presence of KU, on a 2.3 kbp-long DNA substrate. Top, a schematic of the substrate. Red asterisk (*) represents the position of the radioactive label. Bottom, a representative assay analyzed by native agarose gel electrophoresis. **g**, Electrophoretic mobility shift assays with KU, on a nicked 2.3 kbp-long DNA substrate. Top, a schematic of the substrate. Red asterisk (*) represents the position of the radioactive label. Bottom, a representative assay. **h**, Electrophoretic mobility shift assays with KU on a 2.3 kbp-long DNA substrate. Top, a schematic of the substrate. Red asterisk (*) represents the position of the radioactive label. Bottom, a representative assay. **i**, Electrophoretic mobility shift assays with human KU (blue) and yeast Ku (green) on a 5ꞌ overhang DNA substrate. Top, a schematic of the substrate. Red asterisk (*) represents the position of the radioactive label. Bottom, a representative assay. **j**, Electrophoretic mobility shift assays with human KU (blue) and yeast Ku (green), on a 1 nt gap DNA substrate. Top, a schematic of the substrate. Red asterisk (*) represents the position of the radioactive label. Bottom, a representative assay. **k**, Exonuclease assays with ExoIII, in the absence or presence of KU, on a 1 nt gap DNA substrate. Top, a schematic of the substrate. Red asterisk (*) represents the position of the radioactive label. Bottom, a representative assay. **l**, Recombinant WRN KU-binding motif (KBM) mutants (W18G, W1410G or W18G-W1410G) used in this study. The polyacrylamide gels were stained with Coomassie Brilliant Blue. **m**, Helicase assays with WRN wild type (WT) or KU-binding motif (KBM) mutant (W18G-W1410G), in the presence of RPA, on a Y-structured DNA substrate. Top, a schematic of the substrate. Red asterisk (*) represents the position of the radioactive label. Middle, quantitation of DNA unwinding. Averages shown; error bars, SEM; n=3. Bottom, a representative assay. **n**, DNA end resection assays with WRN wild type (WT) or KU-binding motif (KBM) mutant (W18G-W1410G), in the presence of RPA and DNA2, on a 2.2 kbp-long DNA substrate. Top, a schematic of the substrate. Red asterisks (*) represent the positions of the radioactive labels. Bottom, a representative assay. **o**, Recombinant WRN exonuclease-dead (E84A) or helicase-dead (K577M) used in this study. The polyacrylamide gel was stained with Coomassie Brilliant Blue.

**Supplementary Figure 2.**
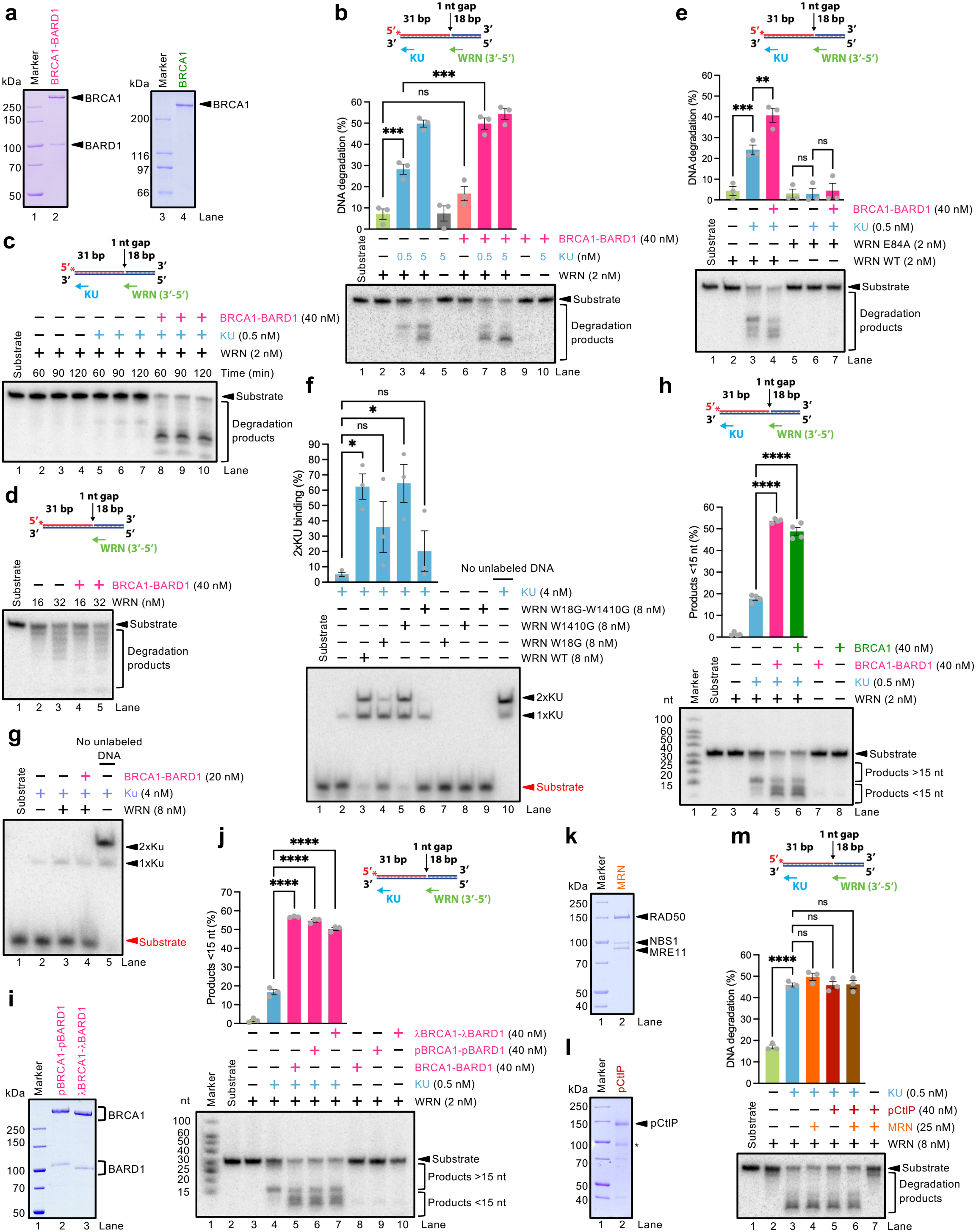
BRCA1–BARD1 promotes WRN exonuclease activity to remove KU from DSBs. **a**, Recombinant BRCA1-BARD1 (left) or BRCA1 (right) used in this study. The polyacrylamide gels were stained with Coomassie Brilliant Blue. **b**, Exonuclease assays with WRN, in the absence or presence of KU and BRCA1-BARD1, on a 1 nt gap DNA substrate. Top, a schematic of the substrate. Red asterisk (*) represents the position of the radioactive label. Middle, quantitation of DNA degradation. Averages shown; error bars, SEM; n=3. (ns) *P=*0.0819 (not significant), (***) *P*=0.0002 (for lanes 2 vs. 3) or *P*=0.0001 (for lanes 3 vs. 7), ordinary one-way ANOVA followed by Sidak multiple t-test. Bottom, a representative assay. **c**, Kinetic exonuclease assays with WRN, in the absence or presence of KU and BRCA1-BARD1, on a 1 nt gap DNA substrate. Top, a schematic of the substrate. Red asterisk (*) represents the position of the radioactive label. Bottom, a representative assay. **d**, Exonuclease assays with WRN, in the absence or presence of BRCA1-BARD1, on a 1 nt gap DNA substrate. Top, a schematic of the substrate. Red asterisk (*) represents the position of the radioactive label. Bottom, a representative assay. **e**, Exonuclease assays with WRN wild type (WT) or exonuclease-dead (E84A), in the absence or presence of KU and BRCA1-BARD1, on a 1 nt gap DNA substrate. Top, a schematic of the substrate. Red asterisk (*) represents the position of the radioactive label. Middle, quantitation of DNA degradation. Averages shown; error bars, SEM; n=3. (ns) *P*>0.99 (for lanes 5 vs. 6) or *P*=0.99 (for lanes 6 vs. 7) (not significant), (**) *P*=0.0015, (***) *P*=0.0002, ordinary one-way ANOVA followed by Sidak multiple t-test. Bottom, a representative assay. **f**, KU displacement assays in the absence or presence of WRN wild type (WT) or KU-binding motif (KBM) mutants (W18G, W1410G or W18G-W1410G), on a 1 nt gap DNA substrate, performed at 100 mM NaCl. Top, quantitation of 2xKU binding (labeled substrate bound by two KU complexes). Averages shown; error bars, SEM; n=3. (ns) *P*=0.31 (for lanes 2 vs. 4) or *P*=0.84 (for lanes 2 vs. 6) (not significant), (*) *P*=0.023 (for lanes 2 vs. 3) or *P*=0.019 (for lanes 2 vs. 5), ordinary one-way ANOVA followed by Sidak multiple t-test. Bottom, a representative assay. **g**, Yeast Ku removal assays in the absence or presence of WRN and BRCA1-BARD1, on a 1 nt gap DNA substrate. A representative assay is shown. **h**, Exonuclease assays with WRN, in the absence or presence of KU and BRCA1-BARD1 or BRCA1, on a 1 nt gap DNA substrate. Top, a schematic of the substrate. Red asterisk (*) represents the position of the radioactive label. Middle, quantitation of DNA degradation products <15 nt. Averages shown; error bars, SEM; n=4. (****) *P*<0.0001, ordinary one-way ANOVA followed by Sidak multiple t-test. Bottom, a representative assay. **i**, Recombinant phosphorylated BRCA1-BARD1 (pBRCA1-pBARD1) or de-phosphorylated BRCA1-BARD1 (λBRCA1-λBARD1) used in this study. The polyacrylamide gel was stained with Coomassie Brilliant Blue. **j**, Exonuclease assays with WRN, in the absence or presence of KU, and BRCA1-BARD1, phosphorylated BRCA1-BARD1 (pBRCA1-pBARD1) or de-phosphorylated BRCA1-BARD1 (λBRCA1-λBARD1), on a 1 nt gap DNA substrate. Top, a schematic of the substrate. Red asterisk (*) represents the position of the radioactive label. Middle, quantitation of DNA degradation products <15 nt. Averages shown; error bars, SEM; n=3. (****) *P*<0.0001, ordinary one-way ANOVA followed by Sidak multiple t-test. Bottom, a representative assay. **k**, Recombinant MRN (MRE11-RAD50-NBS1) complex used in this study. The polyacrylamide gel was stained with Coomassie Brilliant Blue. **l**, Recombinant phosphorylated CtIP (pCtIP) used in this study. The polyacrylamide gel was stained with Coomassie Brilliant Blue. Black asterisk (*) indicates an unspecific band. **m**, Exonuclease assays with WRN, in the absence or presence of KU, MRN and pCtIP, on a 1 nt gap DNA substrate. Top, a schematic of the substrate. Red asterisk (*) represents the position of the radioactive label. Middle, quantitation of DNA degradation. Averages shown; error bars, SEM; n=3. (ns) *P*=0.32 (for lanes 3 vs. 4) or *P*>0.99 (for lanes 3 vs. 5 or for lanes 3 vs. 6) (not significant), (****) *P*<0.0001, ordinary one-way ANOVA followed by Sidak multiple t-test. Bottom, a representative assay.

**Supplementary Figure 3.**
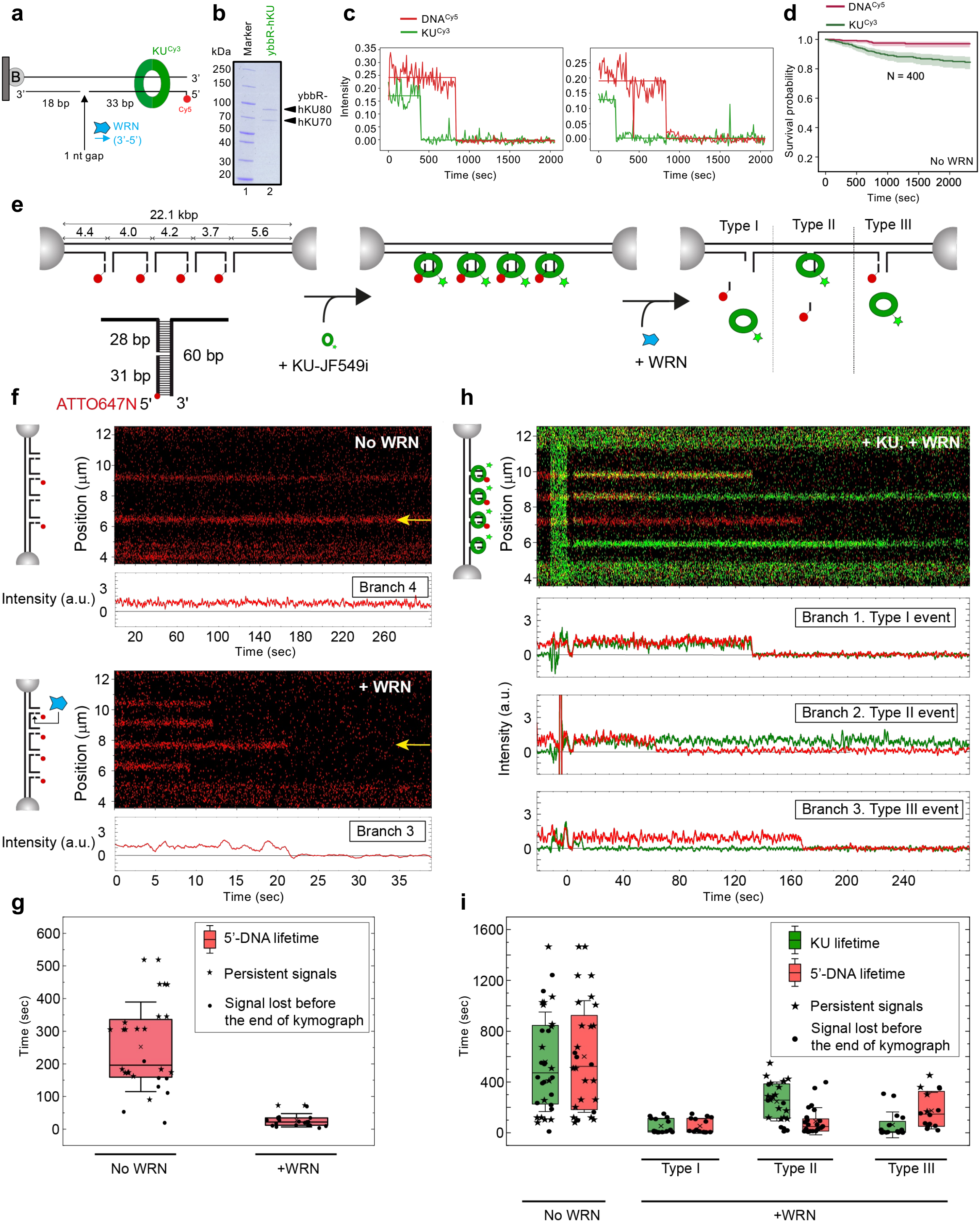
WRN exonuclease decreases lifetimes of KU-DNA ends. **a**, Schematic representation of the ybbR-KU complex loaded on a 1 nt gap DNA substrate with 5ꞌ Cy5 label. WRN loads at the 1 nt gap and degrades towards the 5ꞌ DNA end removing KU. **b,** Recombinant ybbR-KU complex used in this study. The polyacrylamide gel was stained with Coomassie Brilliant Blue. **c,** Two representative graphs containing fluorescent intensity traces of labelled KU (green) and 5ꞌ DNA end (red). Resection of the 5ꞌ DNA end follows shortly after loss of KU from DNA. **d,** DNA (magenta) and KU (green) survival probability in the absence of WRN. Shaded area represents 95% confidence interval. **e,** Schematic of the DNA construct containing four 60 bp-long branches with an internal 1 nt gap, and overview of the C-Trap experimental workflow. The DNA is first briefly exposed to KU-JF549i and subsequently to WRN, giving rise to three types of events: simultaneous loss of DNA and KU signals (type I); loss of the DNA signal before the KU signal (type II); and loss of the KU signal before the DNA signal (type III). **f**, Representative kymographs showing fluorescence of the DNA branches labeled at the 5ꞌ end with ATTO647N under control conditions without WRN (top) and in a channel containing WRN (bottom). Corresponding photon-count time traces of a particular branch (yellow arrow) are shown below each kymograph. Red lines represent the raw signal smoothed using a 50-point Savitzky-Golay filter**. g**, Distribution of ATTO647N (5ꞌ-DNA branch end) fluorescence lifetimes for experiments with and without WRN. Star symbols indicate signals that were still emitting when the DNA tether broke; in these cases, the kymograph duration was taken as the lifetime (underestimated values). Dots indicate signals lost before the end of the kymograph. Crosses denote mean values; horizontal lines indicate medians; error bars, s.d.; n=28 (No WRN) and n=22 (+WRN). **h**, Representative kymograph of an experiment in which KU is bound to the DNA branches and the construct is introduced into a channel containing WRN (time = 0). Fluorescence intensity traces over time from 5’-DNA-ATTO647N (red) and KU-JF549i (green) from the first three branches are shown below. Each branch displays one of the event types defined in e and described in the main text. **i**, Distribution of fluorescence intensity lifetimes for experiments without WRN and with WRN in the presence of fluorescent KU. Star symbols and dots indicate the same as in f. Crosses denote mean values; horizontal lines indicate medians; error bars, s.d.; n>15. No WRN control and type I events in the presence of WRN are gain shown as in Fig. 2h for reference.

**Supplementary Figure 4.**
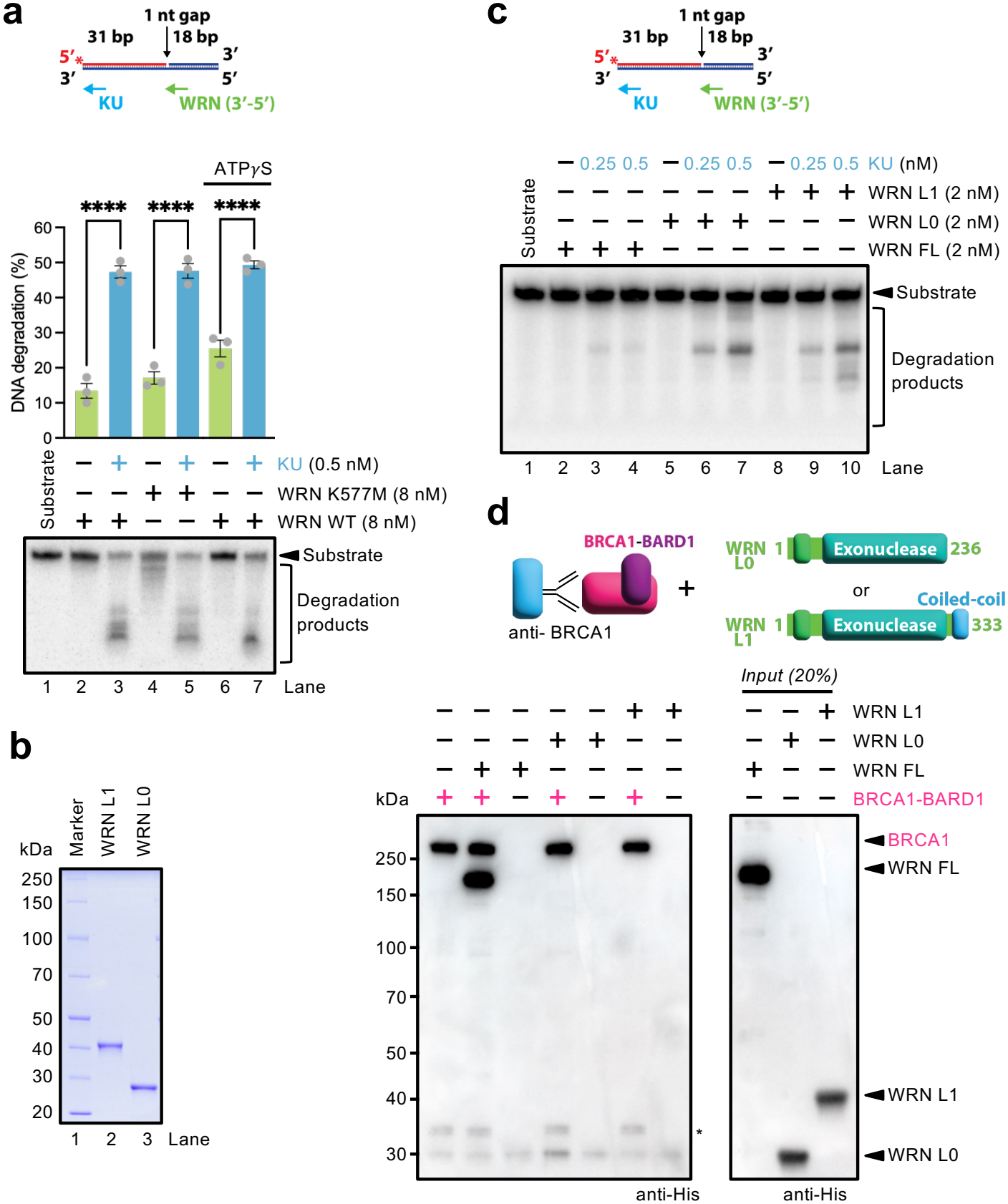
WRN exonuclease removes KU from DSBs independently from its helicase domain. **a**, Exonuclease assays with WRN wild type (WT) or helicase-dead (K577M), in the absence or presence of KU, on a 1 nt gap DNA substrate. Top, a schematic of the substrate. Red asterisk (*) represents the position of the radioactive label. Middle, quantitation of DNA degradation. Averages shown; error bars, SEM; n=3. (****) *P*<0.0001, ordinary one-way ANOVA followed by Sidak multiple t-test. Bottom, a representative assay. **b**, Recombinant WRN L0 and L1 fragments used in this study. The polyacrylamide gel was stained with Coomassie Brilliant Blue. **c**, Exonuclease assays with WRN full-length (FL) or L0 or L1 fragments, in the absence or presence of KU, on a 1 nt gap DNA substrate. Top, a schematic of the substrate. Red asterisk (*) represents the position of the radioactive label. Bottom, a representative assay. **d**, Protein interaction assays with BRCA1-BARD1 (bait) and WRN full-length (FL) or L0 or L1 fragments (prey). Top, a schematic of the assay. Bottom, a representative assay. Black asterisk (*) indicates an unspecific band.

**Supplementary Figure 5.**
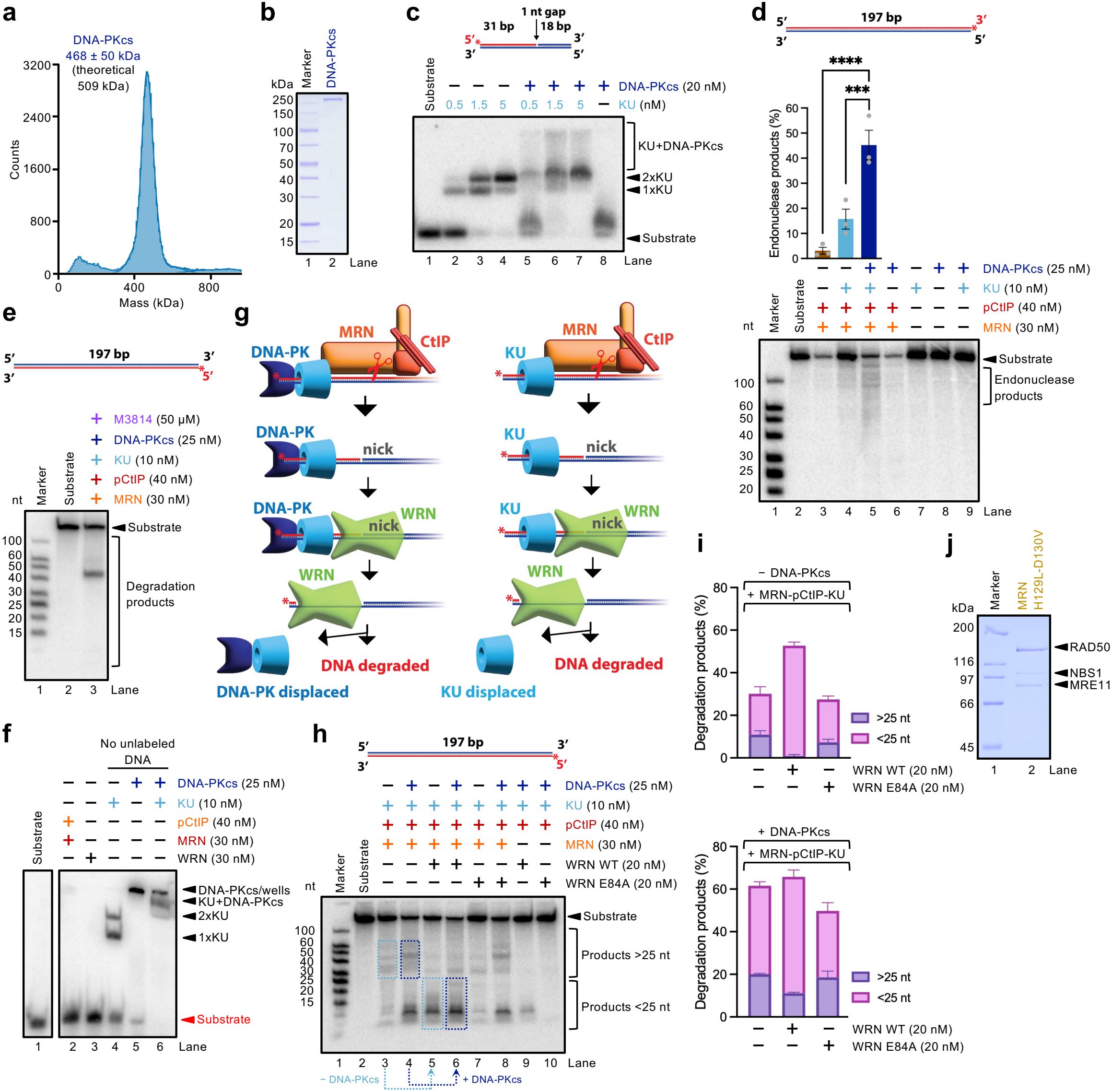
WRN with BRCA1-BARD1 displace KU-DNA-PKcs downstream of DNA incision by MRN-pCtIP. **a**, Molecular weight distributions of DNA-PKcs measured by mass photometry. **b**, Recombinant DNA-PKcs used in this study. The polyacrylamide gel was stained with Coomassie Brilliant Blue. **c**, Electrophoretic mobility shift assays with KU, in the absence or presence of DNA-PKcs, on a 1 nt gap DNA substrate. Top, a schematic of the substrate. Red asterisk (*) represents the position of the radioactive label. Bottom, a representative assay. **d**, DNA end resection assays with MRN-pCtIP, in the absence or presence of KU and DNA-PKcs, on a 197 bp-long DNA substrate. Top, a schematic of the substrate. Red asterisk (*) represents the position of the radioactive label. Middle, quantitation of endonuclease products. Averages shown; error bars, SEM; n=3. (***) *P*=0.0009, (****) *P*<0.0001, ordinary one-way ANOVA followed by Sidak multiple t-test. Bottom, a representative assay. **e**, DNA end resection assays with MRN-pCtIP-KU-DNA-PKcs, in the presence of the DNA-PKcs inhibitor M3814, on a 197 bp-long DNA substrate. Top, a schematic of the substrate. Red asterisk (*) represents the position of the radioactive label. Bottom, a representative assay. **f**, DNA-PK displacement assays in the absence or presence of MRN wild type (WT) or nuclease-dead (H129L-D130V), pCtIP and WRN wild type (WT) or exonuclease-dead (E84A), on a 197 bp-long DNA substrate. Experimental controls for assays such as shown in Fig. 4c are shown. **g**, Schematic of the DNA end resection assays performed with MRN-pCtIP, in the presence of KU and DNA-PKcs (left) or KU alone (right) and WRN. **h**, DNA end resection assays with MRN-pCtIP and KU, in the absence or presence of DNA-PKcs and WRN wild type (WT) or exonuclease-dead (E84A), on a 197 bp-long DNA substrate. Top, a schematic of the substrate. Red asterisk (*) represents the position of the radioactive label. Bottom, a representative assay. Dashed red rectangles and arrow (lanes 3 and 5) indicate samples without DNA-PKcs, dashed blue rectangles and arrow (lanes 4 and 6) indicate samples with DNA-PKcs. **i**, Top, quantitation of DNA degradation products from DNA end resection assays in the absence of DNA-PKcs such as shown in h (lanes 3, 5 and 7). Averages shown; error bars, SEM; n=3. Bottom, quantitation of DNA degradation products from DNA end resection assays in the presence of DNA-PKcs such as shown in h (lanes 4, 6 and 8). Averages shown; error bars, SEM; n=3. **j**, Recombinant MRN nuclease-dead (H129L-D130V) used in this study. The polyacrylamide gel was stained with Coomassie Brilliant Blue.

**Supplementary Figure 6.**
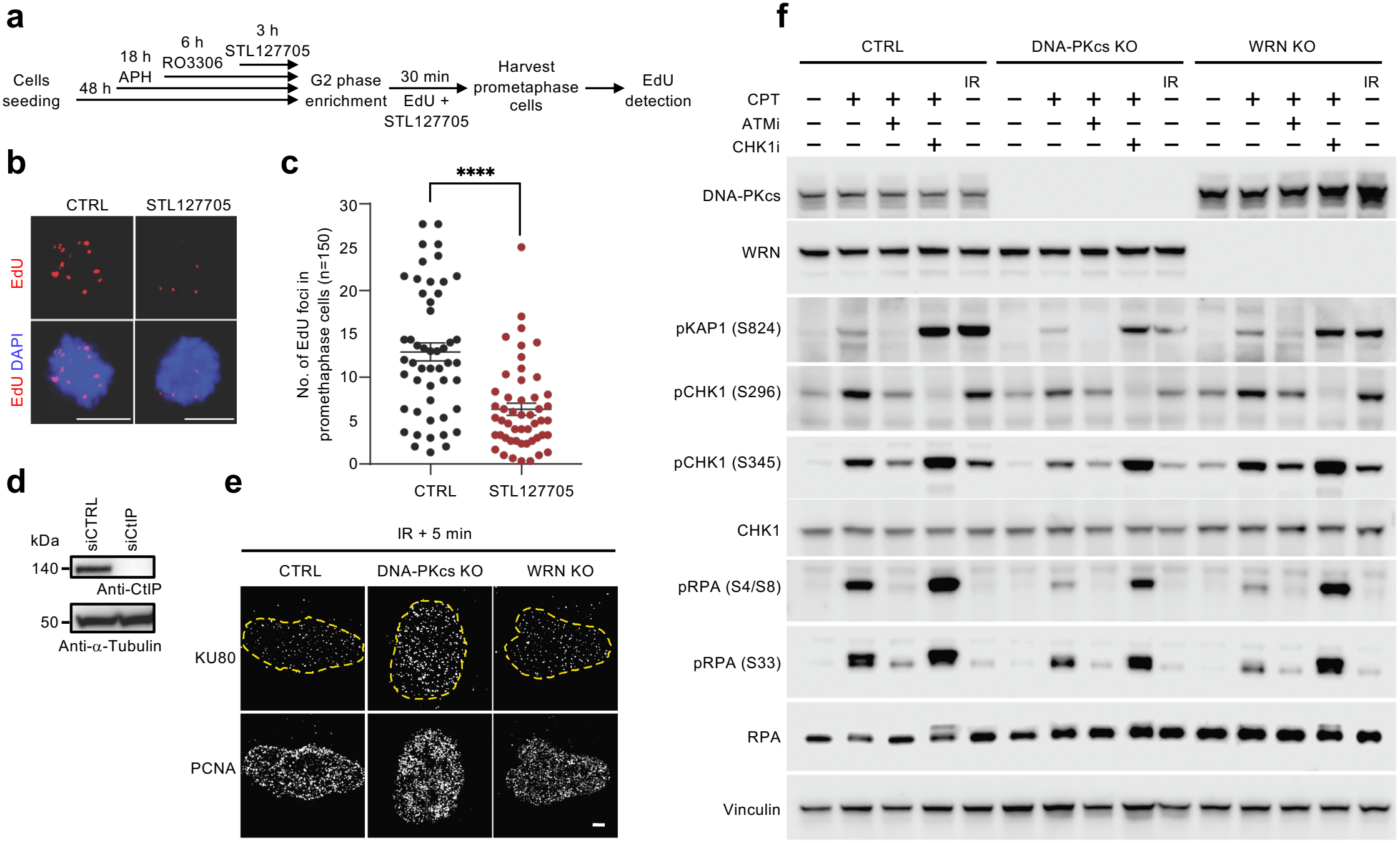
WRN and its interaction with KU controls MiDAS and KU removal from seDSB. **a**, Experimental workflow for analyzing MiDAS in U2OS cells following APH treatment in S-phase and inhibition of KU in early mitosis using the inhibitor STL127705. **b,** Representative immunofluorescence images of prometaphase U2OS cells treated with STL127705 prior to mitosis. In all cases, ongoing MiDAS was labeled using EdU (red), and DNA was stained with DAPI (blue). Scalebars, 10 μm. **c,** Quantitation of EdU foci in prometaphase U2OS cells. Mean shown; error bars, SEM; n=150 (50 cells were analyzed in each condition in each replicate). (****) *P*<0.0001, two-tailed non-parametric Mann–Whitney test. **d,** Western blot analysis of the expression of CtIP in U2OS cells. Tubulin was used as loading control. **e**, Representative pictures of KU foci in irradiated U2OS cells. PCNA staining was used to identify the cells in S phase. Scale bars, 2 µm. **f**, U2OS CTRL, DNA-PKcs KO and WRN KO cells were treated for 2 h with 0.2% DMSO (Mock), 10 nM CHK1i or 10 µM ATMi and, when indicated, with 1 µM CPT for the last hour of incubation. Irradiated cells (IR) received 7.2 Gy of X-Rays and were post-incubated for 5 min. The cells were lysed and analyzed by immunoblotting with the indicated antibodies.

**Supplementary Figure 7.**
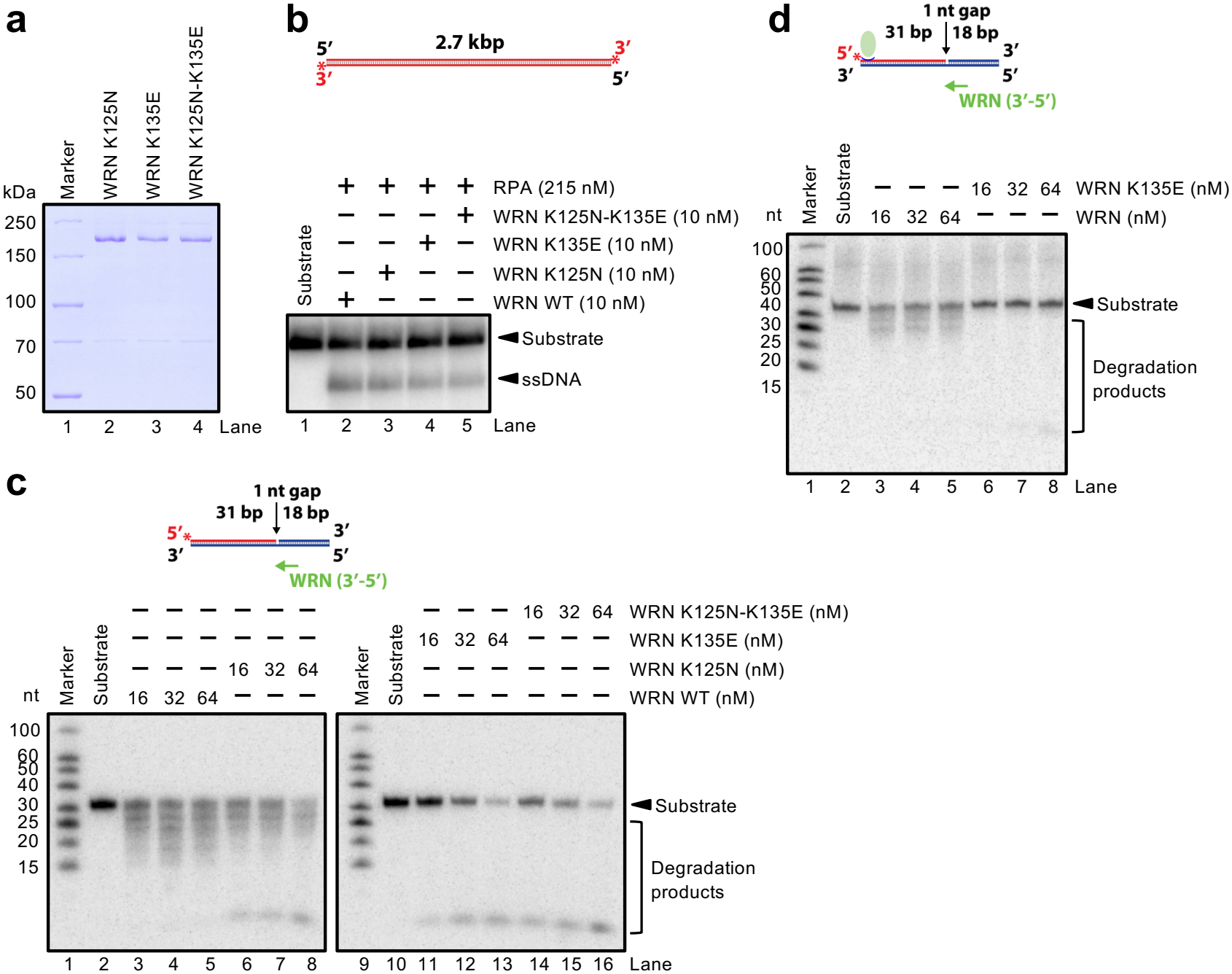
Werner syndrome point mutants exhibit defects in KU removal. **a**, Recombinant Werner syndrome mutants (K125N, K135E or K125N-K135E) used in this study. The polyacrylamide gel was stained with Coomassie Brilliant Blue. **b**, Unwinding assays with WRN wild type (WT) or Werner syndrome mutants (K125N or K135E or K125N-K135E) on a 2.7 kbp-long dsDNA substrate. Top, a schematic of the substrate. Red asterisks (*) represent the position of the radioactive labels. Bottom, a representative assay. **c**, Exonuclease assays with WRN wild type (WT) or Werner syndrome mutants (K125N or K135E or K125N-K135E) on a 1 nt gap DNA substrate. Top, a schematic of the substrate. Red asterisk (*) represents the position of the radioactive label. Bottom, a representative assay. **d,** Exonuclease assays with WRN wild type (WT) or Werner syndrome mutant (K135E) on a 1 nt gap DNA substrate with a blocked 5ꞌ end. Top, a schematic of the substrate. Red asterisk (*) represents the position of the radioactive label and green oval represents biotin-streptavidin block. Bottom, a representative assay.

### Supplementary Tables

**Supplementary Table 1.**
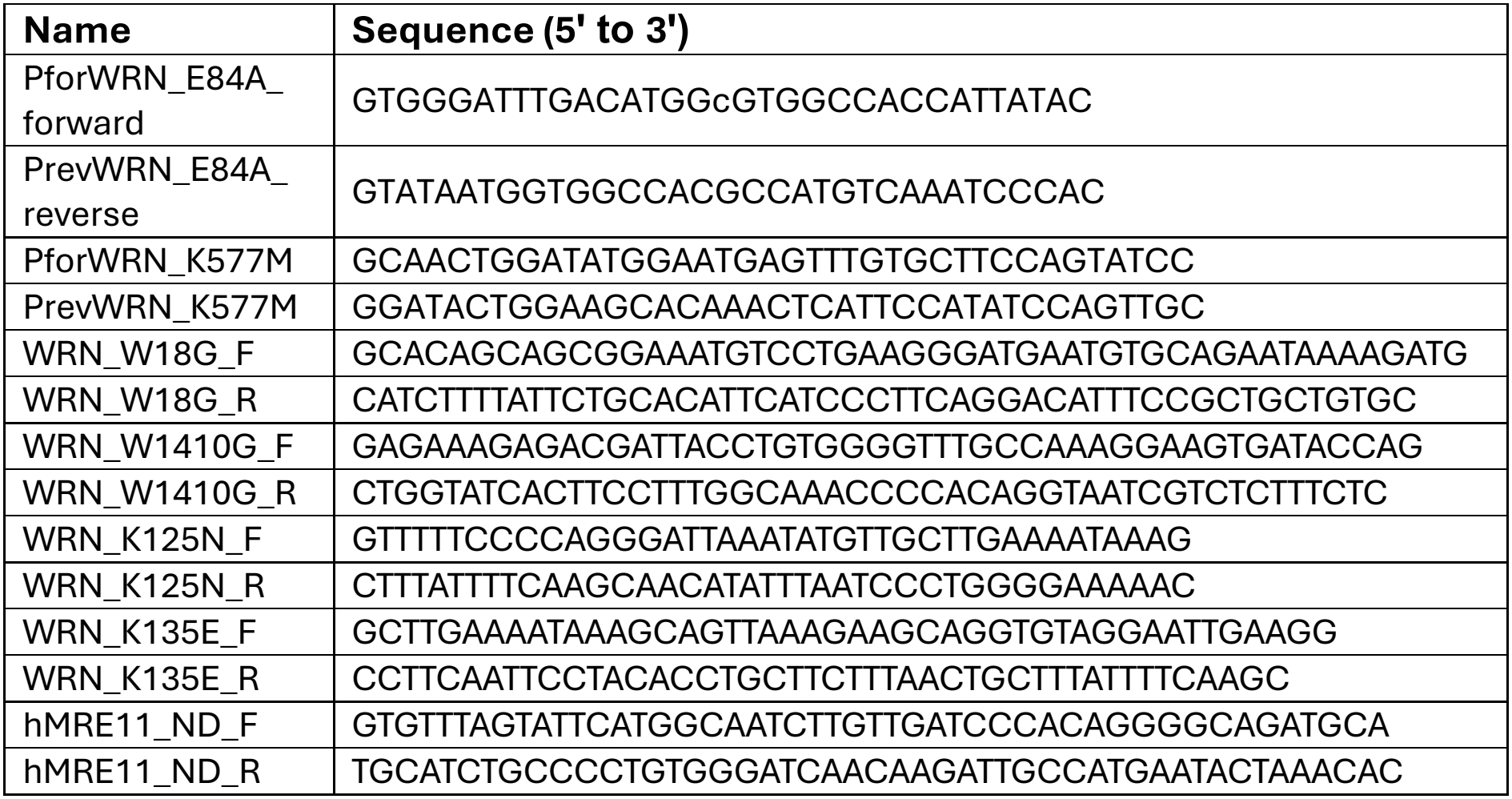
List of oligonucleotides for cloning and site-directed mutagenesis used in this study.

**Supplementary Table 2.**
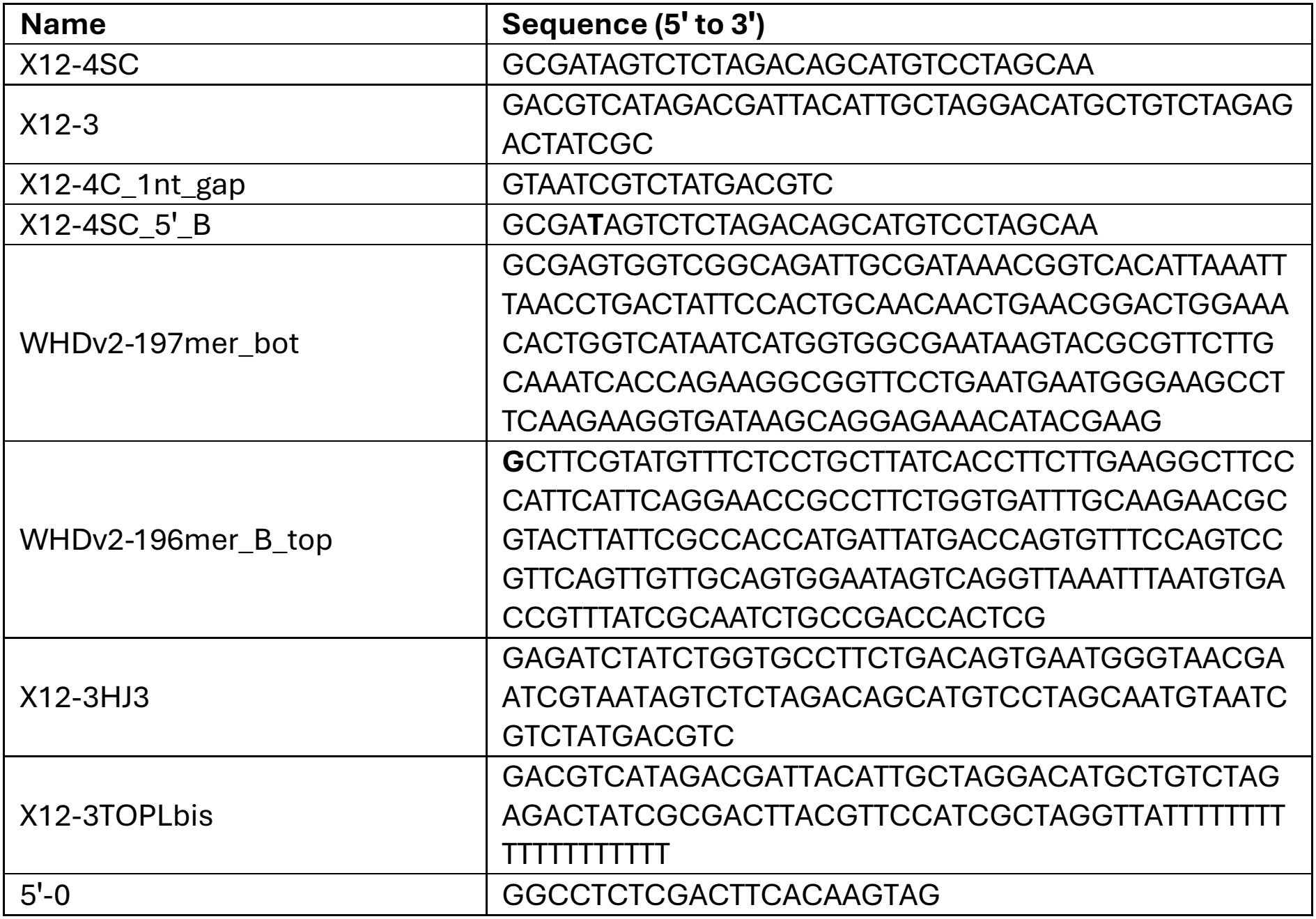
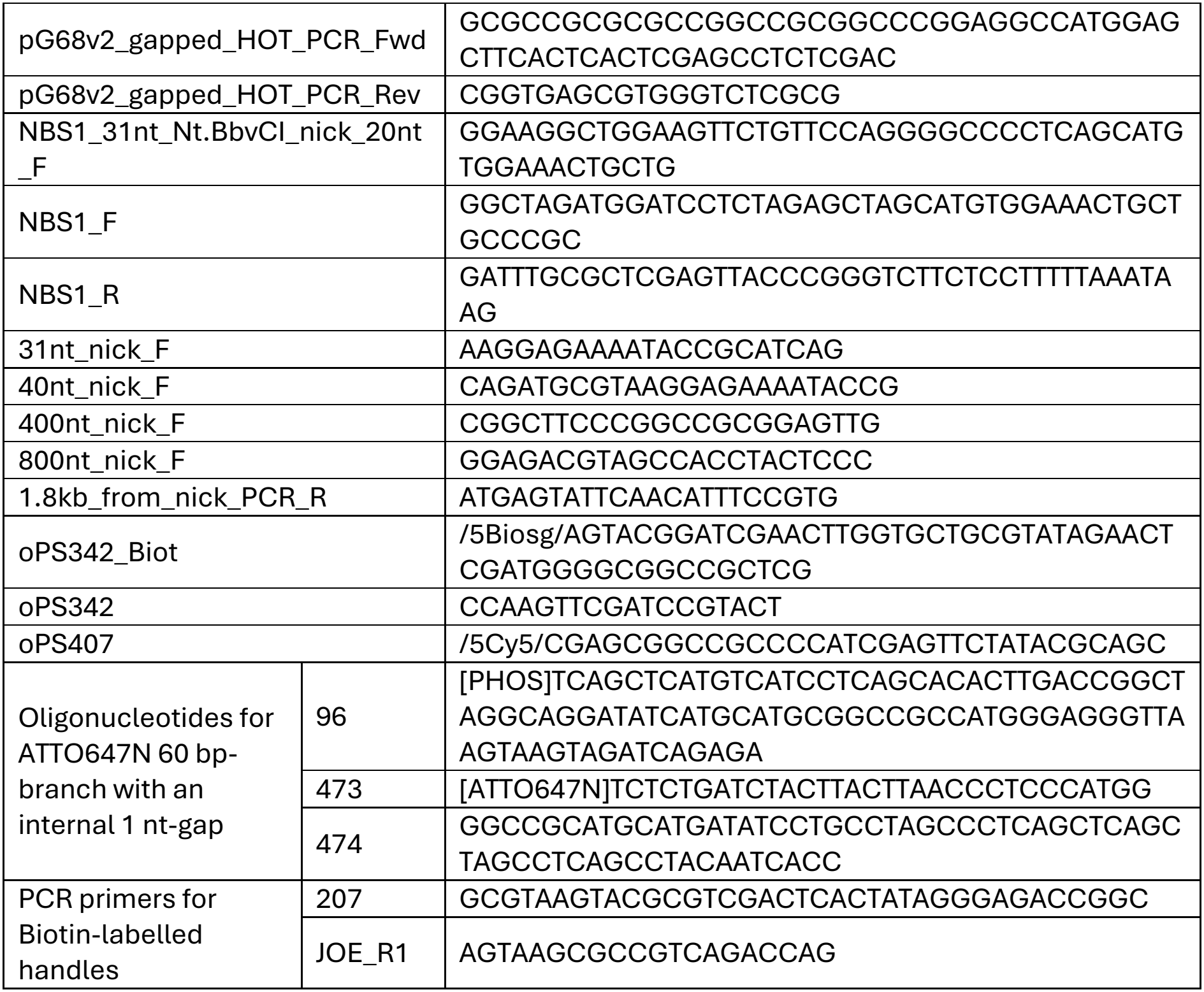
List of oligonucleotides for substrate preparation used in this study. The bold T/G represents the site of the biotin modification.

